# SOX11 reprograms adaptive B cells toward an innate-like fate, driving B-1a expansion and MCL-like lymphoma in mice

**DOI:** 10.64898/2026.12.15.773946

**Authors:** Tim Pieters, Herlinde De Waele, Igor Fijalkowski, Kasper Thorhauge Christensen, Luca Pagliaro, André Almeida, Sara T’Sas, Irem Kaya, Willem Daneels, Ciel De Vriendt, Fritz Offner, Giovanni Roti, Rudi Beyaert, Frank Speleman, Jo Van Dorpe, Panagiotis Ntziachristos, Jens Staal, Pieter Van Vlierberghe, Steven Goossens

## Abstract

Mantle cell lymphoma (MCL) is an aggressive B cell malignancy frequently characterized by aberrant expression of the developmental transcription factor SOX11. Although SOX11 is a hallmark of conventional MCL, its role in disease initiation remains incompletely understood. Using conditional SOX11-overexpressing mouse models, single-cell multi-omics, genetic interaction studies, and transplantation assays, we investigated the impact of SOX11 on lymphocyte development and lymphomagenesis. SOX11 induced a broad shift from adaptive to innate-like lymphocyte fates, characterized by depletion of follicular B cells and expansion of B1a and marginal zone B cells. SOX11-driven B1a cells displayed canonical functional properties, including polyreactive phosphatidylcholine-binding B cell receptors, enhanced BCR signaling, and natural IgM production. Remarkably, SOX11 expression alone was sufficient to induce spontaneous MCL-like lymphoma, while p53 loss and cyclin D2 overexpression accelerated disease onset. Transcriptomic and chromatin accessibility analyses revealed enrichment of both conventional MCL and B1-cell programs, closely resembling human SOX11-positive MCL. Mechanistically, SOX11 promoted lymphomagenesis through multiple routes, including expansion of fetal B cells, reprogramming of adult bone marrow progenitors, and conversion of mature B2 cells toward a B1a-like fate. Both SOX11-induced B1a expansion and MCL-like lymphoma development depended on MALT1 protease activity, and genetic MALT1 inactivation markedly delayed disease progression. These findings demonstrate that SOX11 promotes B cell developmental plasticity by inducing the acquisition of an innate-like B1a-cell identity that confers competence for MCL-like lymphomagenesis. Our work links the acquisition of this developmental identity to malignant transformation and highlights MALT1 protease activity as a therapeutic vulnerability in SOX11-positive MCL.

## Introduction

The immune system provides complementary innate and adaptive defenses against pathogens and endogenous abnormalities. Innate immunity mediates rapid responses through germline-encoded recognition mechanisms, whereas adaptive immunity relies on diversified antigen receptors and clonal selection to generate highly specific and durable responses. This functional distinction also extends to lymphocytes: conventional B and T cells form the core of adaptive immunity, while specialized innate lymphoid cell populations bridge the fast, broad innate immune response and the slower, targeted adaptive immune response^1,2^.

B cell development occurs through successive waves of lymphopoiesis with distinct developmental outputs^3,4^. Fetal lymphopoiesis is strongly biased toward the production of innate-like B1 cells, whereas adult bone marrow (BM) primarily generates conventional B2 cells, which subsequently differentiate through transitional stages in the spleen into follicular (FOB) or marginal zone B (MZB) cells. Unlike conventional B2 cells, B1 cells are long-lived, self-renewing, and provide rapid, T-cell-independent immune protection through the secretion of natural IgM. Their restricted and frequently polyreactive B cell receptor (BCR) repertoire recognizes conserved microbial and self-antigens, including phosphatidylcholine (PtC), thereby contributing to antimicrobial defense, clearance of damaged cells, and maintenance of immune homeostasis^5^. Despite this ontogenetic specialization, B cell developmental programs retain considerable plasticity^6^. The LIN28B–let-7 axis is a central regulator of fetal versus adult lymphopoiesis. By suppressing let-7 microRNAs, LIN28B can reprogram adult BM progenitors toward a fetal-like lymphopoiesis, promoting B1a-cell generation, at least in part through its downstream mediator ARID3A^7,8^. Thus, transcriptional reprogramming can redirect conventional B cell progenitors toward an innate-like B1 fate, although the mechanisms controlling this adaptive-to-innate-like transition and its contribution to B cell malignancy remain poorly understood.

Innate-like lymphocyte populations can serve as cells of origin for lymphoid malignancies, linking developmental immune-cell identity to oncogenic transformation. In particular, the long-lived, self-renewing B1 compartment has been implicated in the development of CD5+ B cell malignancies, with experimental mouse models providing direct evidence that B1a cells can give rise to chronic lymphoblastic leukemia (CLL)- and mantle cell lymphoma (MCL)-like disease^9–11^. These findings suggest that the intrinsic properties of B1 cells, including their capacity for self-renewal and their restricted, frequently autoreactive BCR repertoire, may provide a cellular context permissive for malignant transformation and raise the possibility that B1-like developmental programs contribute to MCL pathogenesis.

MCL is an aggressive B cell malignancy accounting for approximately 3–10% of non-Hodgkin lymphomas^12^. Despite major therapeutic advances, including Bruton tyrosine kinase (BTK) inhibitors, immunotherapies, and anti-CD19 chimeric antigen receptor (CAR)-T cells, MCL remains largely incurable due to frequent relapse and therapeutic resistance^13–19^. The genetic hallmark of MCL is the chromosomal translocation t(11;14)(q13;q32), with subsequent constitutive cyclin D1 overexpression. However, cyclin D1 overexpression alone is a weak oncogenic driver of MCL in mice^20–22^ and additional aberrations, such as *TP53, NOTCH1*, and *CDKN2A* mutations, confer a more aggressive course with inferior outcomes^23–25^. Genetic alterations leading to dysregulation of other D-type cyclins, particularly cyclin D2, have been identified in cyclin D1-negative MCL, highlighting a shared oncogenic role for D-type cyclins in MCL pathogenesis^26–32^. Consistent with this, we previously showed that B cell-specific cyclin D2 overexpression combined with p53 loss drives the development of MCL-like lymphoma in mice^11^. Although these lymphomas exhibit transcriptional and functional features characteristic of B1 cells, supporting a B1-cell origin of MCL-like disease in this model, cyclin D2 overexpression did not expand the B1-cell compartment prior to disease onset.

MCL comprises two major molecular subtypes: the more aggressive conventional MCL, which typically expresses SOX11, and the generally more indolent leukemic non-nodal MCL, which is predominantly SOX11-negative^33,34^. SOX11 is a pioneer transcription factor of the SOX-C family with important functions in embryonic progenitor-cell proliferation, differentiation, and survival, but is largely absent from normal adult tissues^35–37^. Aberrant SOX11 expression occurs in several malignancies and has been implicated in MCL through regulation of BCR signaling, migration, tumor–stromal interactions, immune evasion, and stemness-associated transcriptional programs^38–40^. Although an *Eµ-SOX11* transgenic mouse model has been generated, it developed an MCL-like disease only after long latency or following transplantation^41,42^. Together, these findings demonstrate that two independent oncogenic events associated with MCL, D-type cyclin overexpression and SOX11 expression, converge on the development of MCL-like lymphoma in mice^11,41,42^.

Here, using a conditional SOX11 overexpression mouse model, we demonstrate that SOX11 promotes B cell developmental plasticity, redirecting conventional B2 cell development, which normally gives rise to adaptive lymphocytes, toward an innate-like B1a cell fate. SOX11 overexpression alone was sufficient to induce MCL-like lymphoma, while p53 loss and *Ccnd2* overexpression accelerated disease development. Importantly, our findings reveal that the acquisition of a B1a cell identity is not merely a phenotypic consequence of SOX11 overexpression but confers lymphomagenic competence, enabling these reprogrammed B cells to give rise to MCL-like disease. Together, these findings support a model in which SOX11-driven adaptive-to-innate-like lineage reprogramming establishes a cellular state permissive for malignant transformation, linking the acquisition of a B1a cell identity to MCL pathogenesis.

## Results

### SOX11 induces a switch from adaptive to innate-like lymphocyte fates in mice

To explore the role of SOX11 in lymphoid development, we developed a conditional SOX11 overexpression mouse model (Fig. 1A) using a previously optimized pipeline for targeting the Rosa26 (R26) locus ^43^. *R26-SOX11^tg/tg^* mice were crossed to *CD2-iCre* ^44^ or *Mb1-iCre* ^45^ mice to enable biallelic R26-driven overexpression of *SOX11* in common lymphoid progenitors or Pre-B cells, respectively (Fig. 1A). SOX11-expressing mice showed mild splenomegaly which become more pronounced when SOX11 expression was activated earlier in development (Fig. 1B). To identify changes of immune cell composition in SOX11-expressing lymphocytes, we performed single cell CITE-seq on spleen, peritoneal cavity (PerC) and BM samples from three Cre-negative controls and three *SOX11^CD2^* mice (Fig. 1C). In spleen and PerC, two lymphocyte-rich compartments containing both conventional adaptive and innate-like B- and T-cell populations, SOX11 overexpression induced a marked switch from adaptive-to-innate-like lymphocyte lineages (Fig. 1D-H). Specifically, adaptive lymphocyte populations, such as naïve CD4 and CD8 T-cells, regulatory T cells (Tregs), and follicular B cells (FOBs) were reduced, whereas innate-like populations, such as B1 cells, marginal zone B cells (MZBs) and γδ T1-cells were expanded upon SOX11 overexpression (Fig. 1F-I). The expansion of innate-like B cell populations was not uniform across tissues, with the increase in MZB cells being more pronounced in PerC, despite their predominant localization in the spleen under normal conditions, and the increase in γδ T-cells in the spleen. Notably, the role of SOX11 in promoting γδ T-cell development and driving *LMO2* γδ-like T-cell acute lymphoblastic leukemia (T-ALL), a disease associated with poor clinical outcomes, was explored in detail in an accompanying study (Almeida et al.).

**Figure 1.**
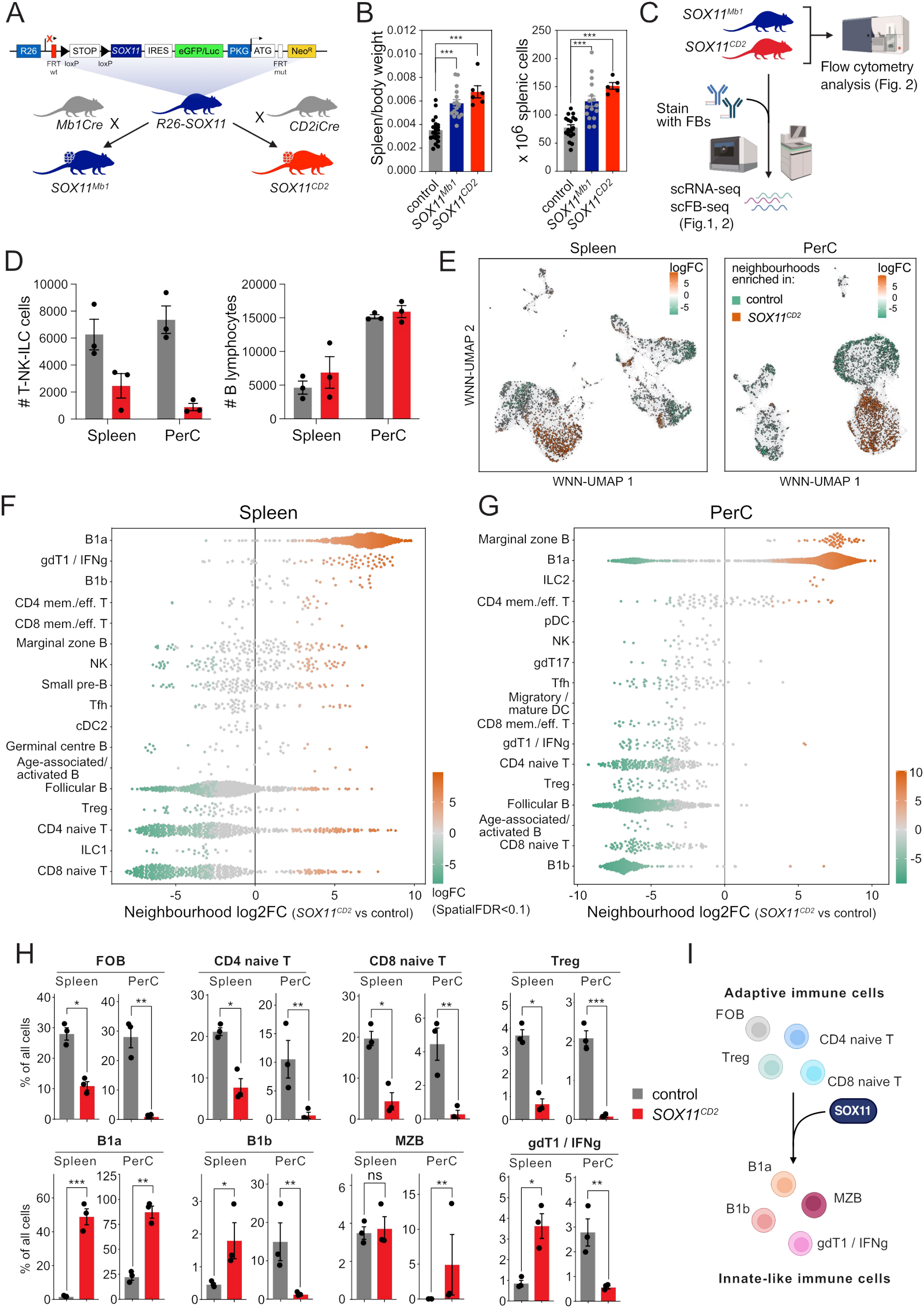
SOX11 overexpression induces an adaptive-to-innate-like B cell fate switch in mice. **(A)** Breeding scheme to obtain *SOX11^tg/tg^;Mb1-Cre^tg/+^* or *SOX11^tg/tg^;CD2iCre^tg/+^* mice (*SOX11^Mb1^* or *SOX11^CD2^*, respectively) **(B)** Bar graphs depicting the spleen-to-body ratio (left) and the total number of cells in the spleen (right) of 9-week-old *SOX11^Mb1^, SOX11^tg/tg^;CD2-iCre^tg/+^* (*SOX11^CD2^*) and Cre-negative littermate control mice. Statistical significance was assessed using a Kruskal–Wallis test followed by Dunn’s multiple-comparisons test. Overall Kruskal–Wallis *p* values were **** *p < 0.0001*. Dunn-adjusted *p* values for individual comparisons were: Spleen/body weight, control versus *SOX11^Mb1^*, *** *p* = 0.0001, control versus *SOX11^CD2^*, *** *p* = 0.0001; spleen cellularity, control versus *SOX11^Mb1^*, *** *p* = 0.0003, control versus *SOX11^CD2^*, *** *p* = 0.0002. Error bars represent SEM. **(C)** Schematic overview of the study design included flow cytometric analysis of two Cre-driven models, as well as single cell RNA sequencing (scRNA-seq) and single cell feature barcodes sequencing (scFB-seq) performed on cells isolated from three *SOX11^CD2^* mice and three Cre-negative littermate controls. **(D)** Bar graphs showing the number of T-natural killer (NK)-innate lymphoid cells (ILCs) (left) and B-lymphocytes (right) in spleen and peritoneal cavity (PerC) from SOX11-overexpressing (*SOX11^CD2^*; n = 3) and Cre-negative littermate control (n = 3) animals. Statistical significance was assessed using a two-tailed Mann-Whitney test. None of the comparisons were significant (p > 0.05). **(E)** Splenic (left) and PerC (right) cells from SOX11-overexpressing (*SOX11^CD2^*; n = 3) and Cre-negative littermate control (n = 3) animals were analyzed by combined scRNA-seq and CITE-seq. Differential abundance was assessed with Milo using k-nearest-neighbor (kNN) neighborhoods defined on the integrated weighted-nearest-neighbor (WNN) graph. Milo neighborhoods projected onto the joint WNN-UMAP. Neighborhoods are positioned at their UMAP centroids and sized by cell number; grey background points represent individual cells. **(F-G)** Neighborhood-level differential abundance of subsets in spleen (F) and PerC (G) are plotted by log2 fold change (*SOX11^CD2^* vs. control), revealing enrichment of B1a and marginal zone B cell states and depletion of several conventional B- and T-cell populations in *SOX11^CD2^* animals. Orange and green indicate neighborhoods significantly enriched in *SOX11^CD2^* and control, respectively (spatial FDR < 0.1); non-significant neighborhoods are grey. **(H)** Bar graphs showing the relative abundance (% of total cells) of adaptive lymphocyte populations, including follicular B cells (FOBs), naïve CD4⁺ and CD8⁺ T cells, and regulatory T cells (Tregs), and innate-like lymphocyte populations, including B1a, B1b, marginal zone B cells (MZBs), and IFNγ-producing γδ T1 (γδT1) cells. Each point represents one mouse (three per genotype per organ). Bars show mean ± SEM for the percentage of all retained cells assigned to each indicated population. Genotypes were compared separately in spleen and PerC using logit-transformed mouse-level proportions and a two-sided, preparation-batch-adjusted limma contrast with robust empirical Bayes moderation (propeller). Benjamini-Hochberg adjustment was applied across all tested cell types within organ. One, two and three asterisks indicate q < 0.05, 0.01 and 0.001, respectively. ns indicates q ≥ 0.05. **(I)** Schematic illustrating the SOX11-induced shift from conventional adaptive toward innate-like lymphocyte states.

### SOX11 redirects adaptive B cell development toward an innate-like B1a fate

When focussing on B cell lymphocytes in the spleen, PerC and BM, we observed that overexpression of SOX11 resulted in a profound reduction of CD23+ FOBs, accompanied by a corresponding expansion of CD5+ B1a cells (Fig. 2A-C), and confirmed by flow cytometry (Fig. 2D-F; Fig. S1A-D). Strikingly, unlike our previously reported cyclin D2-driven MCL-like model^46^, *SOX11-*overexpressing mice exhibited high percentages of circulating CD19^+^B220^low^ B1 cells in PB, which increased progressively with age (Fig. S1E). Across BM, spleen and PerC, FOB populations shared a conserved transcriptional program characterized by expression of *Fcer2a, Ighd, Cr2, Gpr183, Zfp318* and *Sell*, together with genes involved in mature B cell signaling, including *Cd22, Bank1, Rasgrp3* and *Fcrl1* (Table S1). Despite this shared FOB cell identity, tissue-specific transcriptional differences were apparent. BM FOBs displayed a prominent MHC-II antigen-presentation and recirculating mature B cell phenotype, splenic FOBs comprised closely related conventional FOB states, whereas PerC FOBs exhibited a more activated and tissue-adapted phenotype while retaining the core FOB transcriptional program (Fig. S2A, B). Nevertheless, all FOB populations were consistently reduced upon SOX11 overexpression, irrespective of their anatomical location.

**Figure 2.**
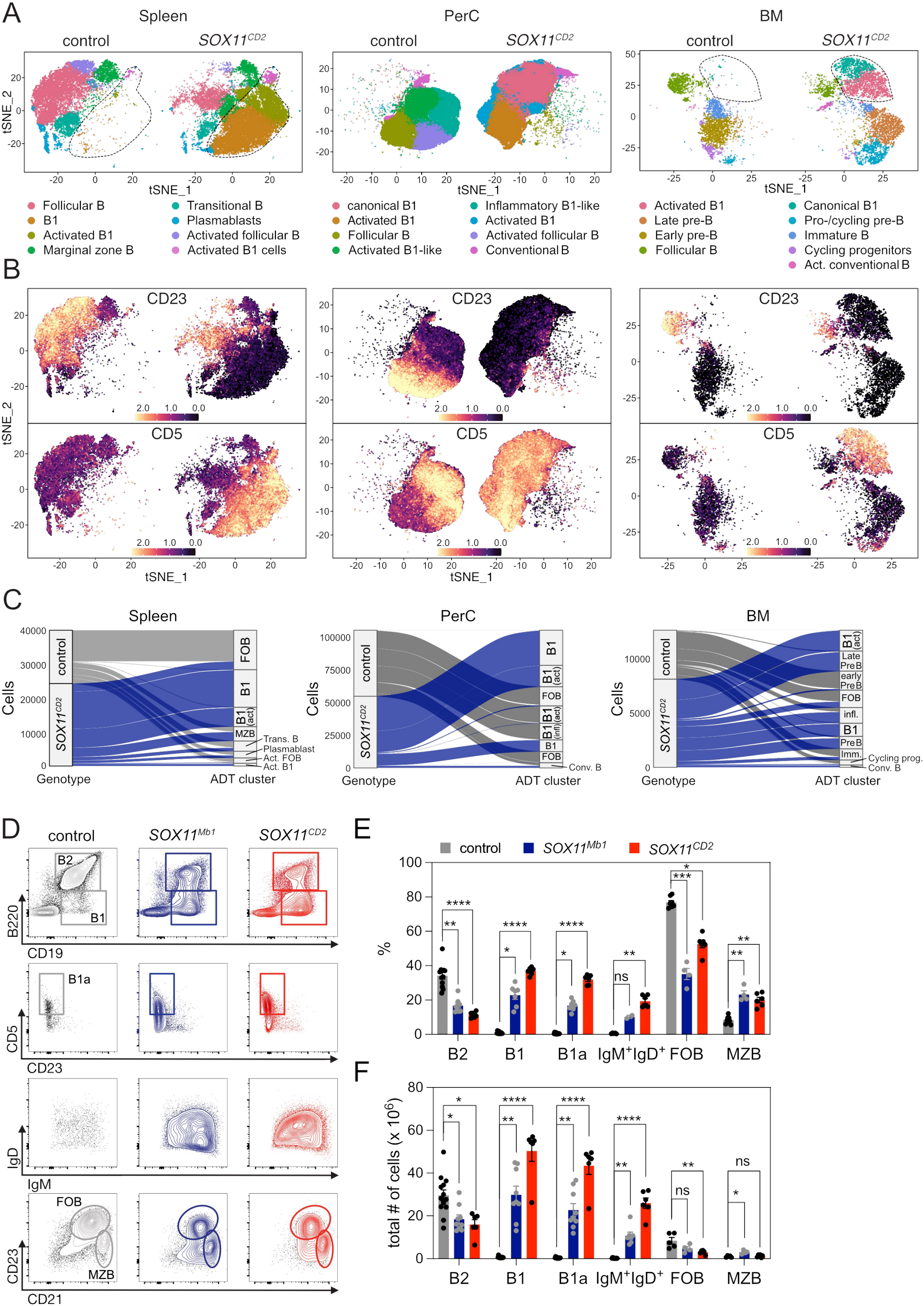
SOX11 overexpression induces an adaptive-to-innate-like B cell fate switch in mice. **(A)** t-SNE plot showing annotated single-cell clusters from control and SOX11-expressing (*SOX11^CD2^)* cells from spleen, peritoneal cavity (PerC) and bone marrow (BM). Clusters were defined based on surface marker expression derived from FB-seq. Dotted lines indicate B1a clusters enriched or specifically induced upon SOX11 expression. **(B)** t-SNE plot as in (A), coloured by CITE-seq cell-surface protein expression of CD23 (marking follicular B cells, FOBs) and CD5 (marking B1a cells). **(C)** Ribbon plot depicting the distribution of retained B cells across CITE-seq ADT-defined clusters according to genotype, including *SOX11^tg/tg^;CD2iCre^tg/+^* mice (*SOX11^CD2^*) or wild-type Cre-negative littermate controls. Data is shown for spleen, PerC or BM. Ribbon widths represent the number of cells assigned to each ADT cluster within each genotype. **(D)** Representative flow cytometric analysis of splenocytes from 9-week-old control, *SOX11^Mb1^*, *or SOX11^CD2^* mice. B2 (CD19^+^B220^+^) and B1 (CD19^+^B220^-^) cells were pregated for single live CD45^+^ cells. B1a (CD19^+^B220^-^CD5^+^CD23^-^) and IgM^+^IgD^+^ cells were gated within the B1 population, whereas FOBs and marginal zone B (MZB) cells were gated within the B2 population. **(E-F)** Bar graphs depicting the frequency (E; plotted as the frequency of live cells, except for FOB and MZB cells, which are expressed as a percentage of their parent B2-cell population) and total number (F) of B2, B1, B1a, IgM^+^IgD^+^, FOB and MZB cells in spleen of flow cytometric data from panel F. Statistical significance was assessed using an Kruskal-Wallis test followed by Dunn’s multiple comparisons test. Each dot represents a different mouse. Error bars denote SEM. **(E)** Overall Kruskal–Wallis *p* values were **** *p < 0.0001* for all subsets except IgM^+^IgD^+^cells (*** *p* = 0.0002). Dunn-adjusted *p* values for individual comparisons from panel G were: B2, control versus *SOX11^Mb1^*, ** *p* = 0.0036, control versus *SOX11^CD2^*, **** *p* < 0.0001; B1, control versus *SOX11^Mb1^*, * *p* = 0.0106, control versus *SOX11^CD2^*, **** *p* < 0.0001; B1a, control versus *SOX11^Mb1^*, * *p* = 0.0106, control versus *SOX11^CD2^*, **** *p* < 0.0001; IgM^+^IgD^+^, control versus *SOX11^Mb1^*, ns *p* = 0.5655, control versus *SOX11^CD2^*, ** *p* = 0.0029; FOB, control versus *SOX11^Mb1^*, *** *p* = 0.0005, control versus *SOX11^CD2^*, *, *p* = 0.0304; MZB, control versus *SOX11^Mb1^*, ** *p* = 0.0044, control versus *SOX11^CD2^*, **, *p* = 0.0077. **(F)** Overall Kruskal–Wallis *p* values for panel H were **** *p* < 0.0001 for all subsets except B2 cells (** *p* = 0.0044), FOB cells (** *p* = 0.0026) and MZB cells (** *p* = 0.0062). Dunn-adjusted *p* values for individual comparisons were: B2, control versus *SOX11^Mb1^*, * *p* = 0.0101, control versus *SOX11^CD2^*, * *p* = 0.0172; B1, control versus *SOX11^Mb1^*, ** *p* = 0.0024, control versus *SOX11^CD2^*, **** *p* < 0.0001; B1a, control versus *SOX11^Mb1^*, ** *p* = 0.0030, control versus *SOX11^CD2^*, **** *p* < 0.0001; IgM^+^IgD^+^, control versus *SOX11^Mb1^*, ** *p* = 0.0093, control versus *SOX11^CD2^*, **** *p* < 0.0001; FOB, control versus *SOX11^Mb1^*, ns, *p* > 0.5, control versus *SOX11^CD2^*, **, *p* = 0.0047; MZB, control versus *SOX11^Mb1^*, * *p* = 0.0139, control versus *SOX11^CD2^*, ns, *p* > 0.5. ns: not significant.

Conversely, SOX11 expression induced the emergence and expansion of multiple B1-like populations across the BM, spleen and PerC. Although these populations exhibited substantial tissue- and state-specific transcriptional heterogeneity, they shared a common B1-associated transcriptional identity characterized by recurrent expression of established B1 genes, including *Bhlhe41, Tbc1d9, Cd9, Pstpip2, Zbtb32, Csf2rb, Fcrl5* and *Cd300lf* (Fig. S2C, D; Table S1). The PerC, which harbors both B1a and B1b cells, allowed assessment of changes in B1-cell composition following *SOX11* overexpression. Whereas B1b cells predominated in control mice, SOX11 overexpression shifted the PerC B1 compartment towards a B1a-dominant phenotype (Fig. S2D). Transcriptional comparison with WT B1 cells revealed that SOX11-induced B1 populations retained a canonical B1 transcriptional identity while acquiring a distinct SOX11-associated program, including increased expression of *Il5ra* and *Lysmd2* in activated subsets (Fig. S2D). Collectively, these findings demonstrate that SOX11 drives an adaptive-to-innate-like lineage fate switch within the B cell compartment, characterized by a pronounced shift from FOBs toward a B1a cell identity. Across multiple anatomical sites, SOX11 imposes a shared B1-like transcriptional program, while retaining distinct tissue- and activation-dependent transcriptional signatures.

To determine whether the SOX11-driven B1 phenotype depends on the developmental timing of SOX11 activation, we induced SOX11 expression either in early lymphoid progenitors (CD2-iCre) or in Pre-B cells (Mb1-Cre) and quantified B1a frequencies in the PerC, spleen and BM of 9-week-old transgenic and littermate control mice. Both the relative frequencies and absolute number of B1a cells were substantially higher in *SOX11^CD2^* than in *SOX11^Mb1^* mice, indicating that SOX11 expression at earlier stages of lymphoid development promotes a more pronounced B1a-cell phenotype (Fig. 2D-F; S1A-D). Moreover, the B1 phenotype became progressively more pronounced with age (Fig. S3A-C). Because *CD2-icre* is active in common lymphoid progenitors and therefore drives transgene expression in both B- and T-cell lineages, we sought to exclude a potential contribution of SOX11-expressing T-cells to the observed B1 phenotype. To this end, we crossed *R26-SOX11* mice with the T-cell specific *Lck-Cre* driver ^47^. The resulting *R26-SOX11^tg/tg^;Lck-Cre^tg/+^* (hereafter named *SOX11^Lck^*) mice showed no detectable Cre-reporter (eGFP) activity in B cells and, accordingly, did not display the B1-cell and MZB cell expansion observed in *SOX11^CD2^* mice, while FOB levels remained unaffected (Fig. S4A-B). These findings demonstrate that the B1-cell phenotype arises through B cell intrinsic SOX11 expression rather than through indirect effects of SOX11-expressing T cells.

We next investigated whether SOX11-induced B1a cells exhibited the functional characteristics of *bona fide* B1a cells. B1a cells are characterized by a BCR repertoire biased toward bacterial and self-antigens, including phosphatidylcholine (PtC). Using fluorescent PtC liposomes, we detected PtC-reactive SOX11-expressing cells in the PerC, spleen and BM, with higher frequencies of PtC-reactive cells in *SOX11^CD2^* than in *SOX11^Mb1^* mice (Fig. S4C-D). To determine whether recognition of these antigens translated into activate BCR signaling, we assessed phosphorylation of Bruton’s tyrosine kinase (BTK) at tyrosine 223 (Y223), a key marker of BTK activation, by phospho-flow cytometry. Splenocytes from healthy *SOX11^Mb1^* mice exhibited elevated phospho-BTK (Y223) levels compared with Cre-negative littermate controls (Fig. S4E). Finally, we evaluated serum IgM production, a defining effector function of B1a cells that contributes to early defence against bacterial and viral infections^5,48^. Consistent with enhanced B1a-cell activity, *SOX11^Mb1^* mice displayed modestly but reproducibly elevated serum IgM levels relative to controls (Fig. S4F). Taken together, these data provide phenotypic, transcriptional, and functional evidence that SOX11 induces *bona fide* B1a cells.

### SOX11 overexpression induces spontaneous MCL-like lymphoma in mice

Given their capacity for self-renewal and chronic stimulation by self-antigens, B1a cells represent a plausible cell of origin for SOX11-driven murine MCL-like lymphomas. Persistent self-antigen-mediated BCR signaling may support long-term maintenance of these cells while simultaneously rendering them particularly susceptible to oncogenic transformation. To functionally evaluate whether SOX11-induced innate-like populations contribute to hematological malignancies, we monitored aging cohorts of *SOX11^Mb1^* or *SOX11^CD2^* mice. In contrast to the previously study reported Eµ-SOX11 model, in which spontaneous MCL-like lymphoma developed only after prolonged latency (median survival, 84 weeks)^42^, spontaneous lymphomas arose in 12 of 15 (80%) *SOX11^Mb1^* mice and in all 14 (100%) *SOX11^CD2^* mice, with markedly shorter median survival of 59 and 34 weeks, respectively (Fig. 3A). Notably, *SOX11^CD2^* mice, in which SOX11 expression is initiated earlier during lymphoid development, developed lymphomas significantly faster than *SOX11^Mb1^* mice (Fig. 3A). This accelerated disease onset coincided with a more pronounced expansion of the B1-cell compartment, suggesting a potential correlation between the extent of SOX11-induced B1-cell expansion and lymphoma development. The resulting lymphomas displayed a CD19^+^ CD5^+^CD23^−^ immunophenotype characteristic of human conventional MCL ^49^ (Fig. 3B,C), along with coexpression of IgM and IgD, consistent with a mature, naïve, B cell phenotype (Fig. 3B,C). SOX11-overexpressing mice developed splenomegaly (Fig. 3D), accompanied by disruption of splenic architecture and infiltration of the small intestine, a hallmark of MCL (Fig. 3E,F). Histopathological examination revealed lymphomas composed of monomorphic, small-sized lymphoid cells with irregular, hyperchromatic nuclei (Fig. 3E,F). Collectively, these findings demonstrate that SOX11 overexpression is sufficient to drive the spontaneous development of MCL-like lymphoma in mice and that earlier activation of SOX11 during lymphoid development accelerates disease onset.

**Figure 3.**
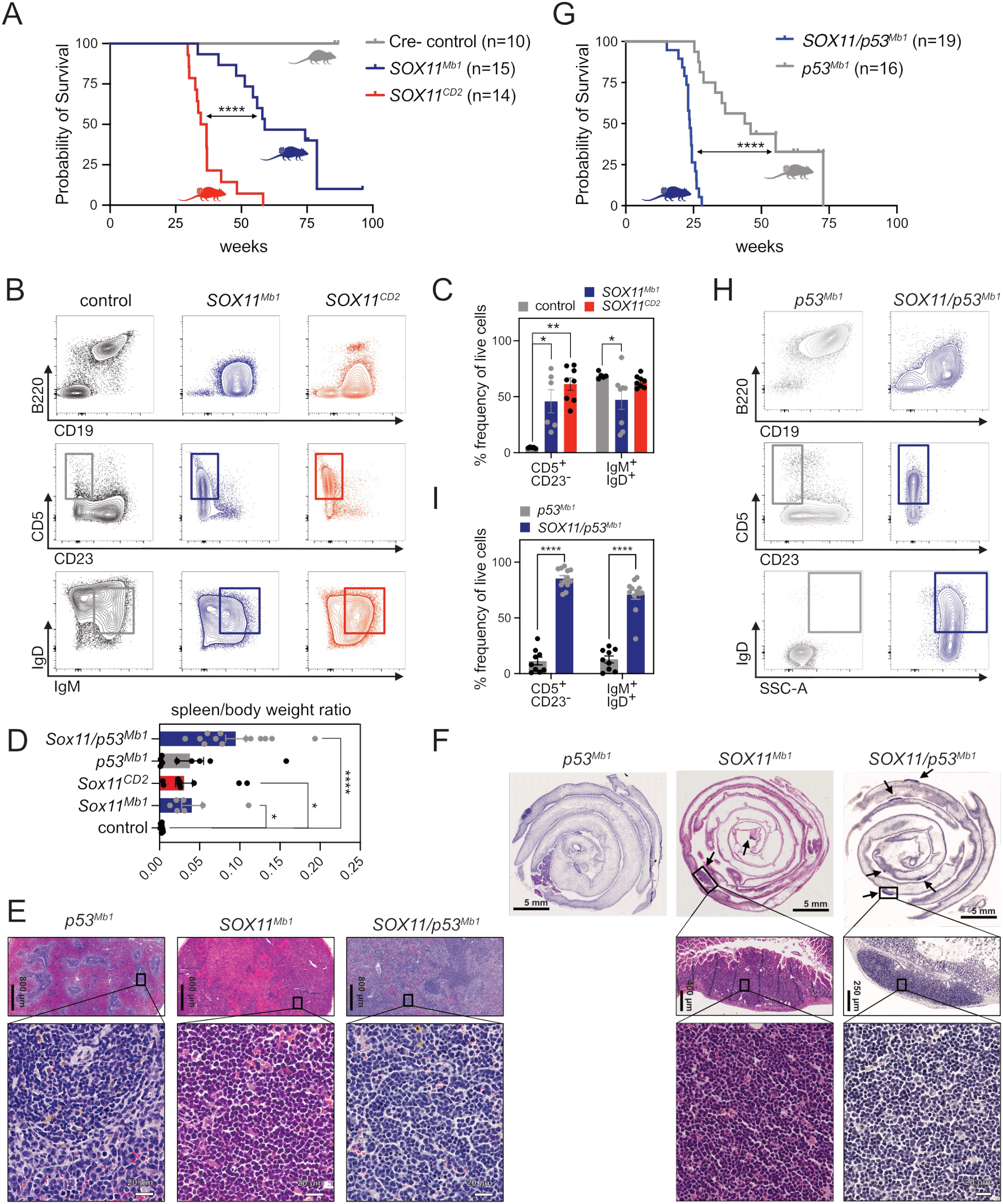
SOX11 overexpression alone or in combination with p53 loss drives MCL-like lymphoma in mice. **(A)** Kaplan-Meier survival curve of *SOX11^Mb1^* (blue curve, n = 15), *SOX11^CD2^* (red curve, n = 14), or Cre-negative littermate control mice (grey curve, n = 10). A log-rank (Mantel-Cox) test was used to compare the curves from control and *SOX11^Mb1^* (**** *p* < 0.0001), control and *SOX11^CD2^* (**** *p* < 0.0001), and *SOX11^Mb1^* and *SOX11^CD2^* (**** *p* < 0.0001) mice. **(B)** Representative flow cytometric analysis of splenic MCL-like lymphomas from *SOX11^tg/tg^;Mb1-Cre^tg/+^* or *SOX11^tg/tg^;CD2iCre^tg/+^* mice (*SOX11^Mb1^* or *SOX11^CD2^*, respectively) mice, and of a spleen from a Cre-negative littermate control. MCL-like lymphoma cells were identified as CD19^+^B220^-^CD5^+^CD23^-^ and were pregated for single live CD45^+^ cells. **(C)** Bar graphs depicting the frequencies of CD5^+^CD23^-^ cells (pregated for single live CD45^+^CD19^+^ cells) and IgM^+^IgD^+^ cells (pregated for single live CD45^+^CD19^+^CD5^+^CD23^-^ cells), both expressed as a percentage of live cells, based on the flow cytometric analysis shown in panel C. Each dot represents a different tumor. Error bars depict SEM. Statistical significance was assessed using an Kruskal-Wallis test followed by Dunn’s multiple comparisons test. Overall Kruskal-Wallis *p* values were *** *p* = 0.0006 (CD5^+^CD23^-^), * *p* = 0.0126 (IgM^+^IgD^+^). Dunn-adjusted *p* values for pairwise comparisons between control and each of the other groups were as follows: CD5^+^CD23^-^, * *p* = 0.0430, ** *p* = 0.0016; IgM^+^IgD^+^, * *p* = 0.0103. All other comparisons were not significant (*p* > 0.05). **(D)** Bar graph showing the spleen-to-body weight ratio of *SOX11^Mb1^*, *SOX11^CD2^*, *p53^Mb1^*, *SOX11/p53^Mb1^* or Cre-negative littermate control mice. Each dot represents a different mouse. Error bars depict SEM. Statistical significance was assessed using an Kruskal-Wallis test (**** *p* < 0.0001) followed by Dunn’s multiple comparisons test. Dunn-adjusted *p* values for pairwise comparisons between control and each of the other groups were as follows: **** *p* < 0.0001, * *p* = 0.0436 (control vs *SOX11^Mb1^*), * *p* = 0.0294 (control vs *SOX11^CD2^*). All other comparisons were not significant (*p* > 0.05). **(E,F)** Representative hematoxylin and eosin (H&E)-stained paraformaldehyde-fixed paraffin sections of spleen (E) small intestine (SI, F) from *p53^Mb1^, SOX11^Mb1^*, and *SOX11/p53^Mb1^* mice. Scale bars: spleen, 800 µm (black) and 20 µm (white); SI Swiss rolls, 5 mm; SI overview, 250 µm (black); SI magnifications, 20 µm (white). Black arrows indicate intestinal lymphoid infiltrates, shown at higher magnification below. **(G)** Kaplan-Meier survival curve of *SOX11/p53^Mb1^*; n = 18) or *p53^Mb1^* mice (n = 16). A log-rank (Mantel-Cox) test was used to compare the two curves and showed a significant difference (p-value: **** *p* < 0.0001). **(H)** Flow cytometric analysis of splenic lymphomas from *SOX11/p53^Mb1^* or *p53^Mb1^* mice or from a spleen from a Cre-negative littermate control. Similar gating strategy as in C. **(I)** Bar graphs depicting the frequency of B2, B1, B1a, IgM^+^, and IgD^+^ cells (plotted as the frequency of live cells). Each dot represents a different mouse. A Mann-Withney test was performed to calculate statistical difference between *SOX11/p53^Mb1^* and *p53^Mb1^* lymphomas. p-value: **** *p* < 0.0001. Error bars depict SEM.

### SOX11 synergizes with p53 loss in B cells to form aggressive MCL-like lymphomas in mice

Given that loss-of-function mutations in the tumor suppressor gene *TP53* are recurrent in MCL and strongly associated with high-risk disease, therapy resistance and poor clinical outcome^50–54^, we investigated whether SOX11 overexpression cooperates with p53 deficiency to promote aggressive MCL-like lymphomagenesis in mice. Conditional *R26-SOX11* mice were crossed with conditional p53-knockout animals (*p53^fl/fl^*) and Mb1-Cre mice^45^. Consistent with our previous findings^11^, loss of p53 alone resulted in the development of a wide variety of B cell malignancies in 69% (11 of 16) of *p53^fl/fl^;Mb1-Cre^tg/+^* (hereafter referred to as *p53^Mb1^*) mice, with a median survival of 315 d (Fig. 3G, grey curve). In combination with SOX11 overexpression, all *R26-SOX11^tg/tg^;p53^fl/fl^;Mb1-Cre^tg/+^* mice (hereafter referred to as *SOX11/p53^Mb1^*) develop lymphadenopathies significantly sooner, with a median survival of 165 d (Fig. 3G, dark blue curve). Detailed flow cytometric analysis demonstrated that none of the analyzed *p53^Mb1^* lymphomas had an MCL-like immunophenotype. By contrast, all *SOX11/p53^Mb1^* (19/19) lymphomas exhibited a CD19^+^CD20^+^CD5^+^CD23^−^ immunophenotype (Fig. 3H,I). Furthermore, MCL-like *SOX11/p53^Mb1^* lymphomas consistently expressed both IgM and IgD, in line with human conventional MCLs, which are considered the oncogenic counterpart of naive mature B cells (Fig. 3H,I). All mice developed splenomegaly and displayed more frequent infiltration of proliferating tumor cells in the small intestine than *p53^Mb1^* mice (Fig. 3E,F). Based on these observations, we conclude that SOX11 overexpression increased disease penetrance (69% to 100%), shortened disease latency (315 to 165 d), and converted a heterogeneous spectrum of B cell malignancies into a fully penetrant MCL-like lymphoma phenotype (0% to 100%).

We previously demonstrated that p53 loss also cooperates with overexpression of the cell cycle regulator *Ccnd2*^11^. We therefore investigated whether combining three oncogenic lesions, namely overexpression of *Ccnd2*, *SOX11* and loss of p53 would enable even faster onset of formation of MCL-like lymphoma. To test this, we crossed the conditional *Ccnd2* overexpression mouse model^11^ with *SOX11/p53^Mb1^* mice. Survival analysis revealed that the resulting *Ccnd2/SOX11/p53^Mb1^* mice showed a modest but statistically significant acceleration of lymphoma onset (Fig. S5A,B; median survival: 134 d) and exhibited splenomegaly and an MCL-like immunophenotype (Fig. S5C-F). Collectively, these findings demonstrate that SOX11 overexpression cooperates with the loss of p53 and D-type cyclin overexpression to drive development of MCL-like lymphomas in mice.

### SOX11-driven B cell lymphomas feature transcriptional activity and chromatin accessibility in MCL/B1a-specific genes

To map the transcriptional and chromatin landscape in MCL-like SOX11-driven lymphomas, we performed RNAseq and ATACseq analysis on lymphomas arising in *SOX11/p53^Mb1^* and *p53^Mb1^* mice (Fig. 4A). Transcriptome-wide analysis revealed a clear separation of SOX11-driven MCL-like and non-MCL-like *p53^Mb1^* lymphomas by principal component analysis (PCA; Fig. 4B). Differential gene expression analysis identified 411 upregulated and 285 downregulated genes in *SOX11/p53^Mb1^* lymphomas (Fig. 4C; Table S2). Gene set enrichment analysis (GSEA) of the pre-ranked *SOX11/p53^Mb1^* versus *p53^Mb1^* transcriptional profile demonstrated a significant enrichment for the top 100 genes associated with conventional MCL (cMCL) in a primary patient cohort^55^ (Fig 4D; *p* = 4.45 × 10⁻⁴). This association was independently validated in a second MCL cohort^38^, in which genes upregulated in SOX11-positive relative to SOX11-negative MCL were likewise enriched in *SOX11/p53^Mb1^* lymphoma (Fig. S6A, *p* = 0.037). Moreover, GSEA of published gene expression profiles from various B cell lymphoma subtypes ^55^, using a signature comprising genes upregulated in *SOX11/p53^Mb1^* compared to *p53^Mb1^* murine lymphomas, revealed a striking preferential enrichment in conventional MCL (Fig. 4E). Consistent with the genome-wide analysis, published cMCL classifier genes, including *Nrep, Crim1, Fnbp1l,* and *Ninl*, were preferentially expressed in *SOX11/p53^Mb1^* lymphomas (Fig. S6B). Specifically, 4 of 10 conserved genes from the Navarro et al. cMCL classifier^55^ and 5 of 8 conserved genes from the Clot et al. cMCL classifier^56^, were significantly upregulated, whereas none were significantly increased in *p53^Mb1^* lymphomas (Fig. S6B). Notably, increased expression of these MCL-associated genes was accompanied by increased chromatin accessibility at their corresponding regulatory regions in *SOX11/p53^Mb1^* lymphomas, linking the cMCL-like transcriptional program to SOX11-associated remodeling of the chromatin landscape (Fig. 4F).

**Figure 4.**
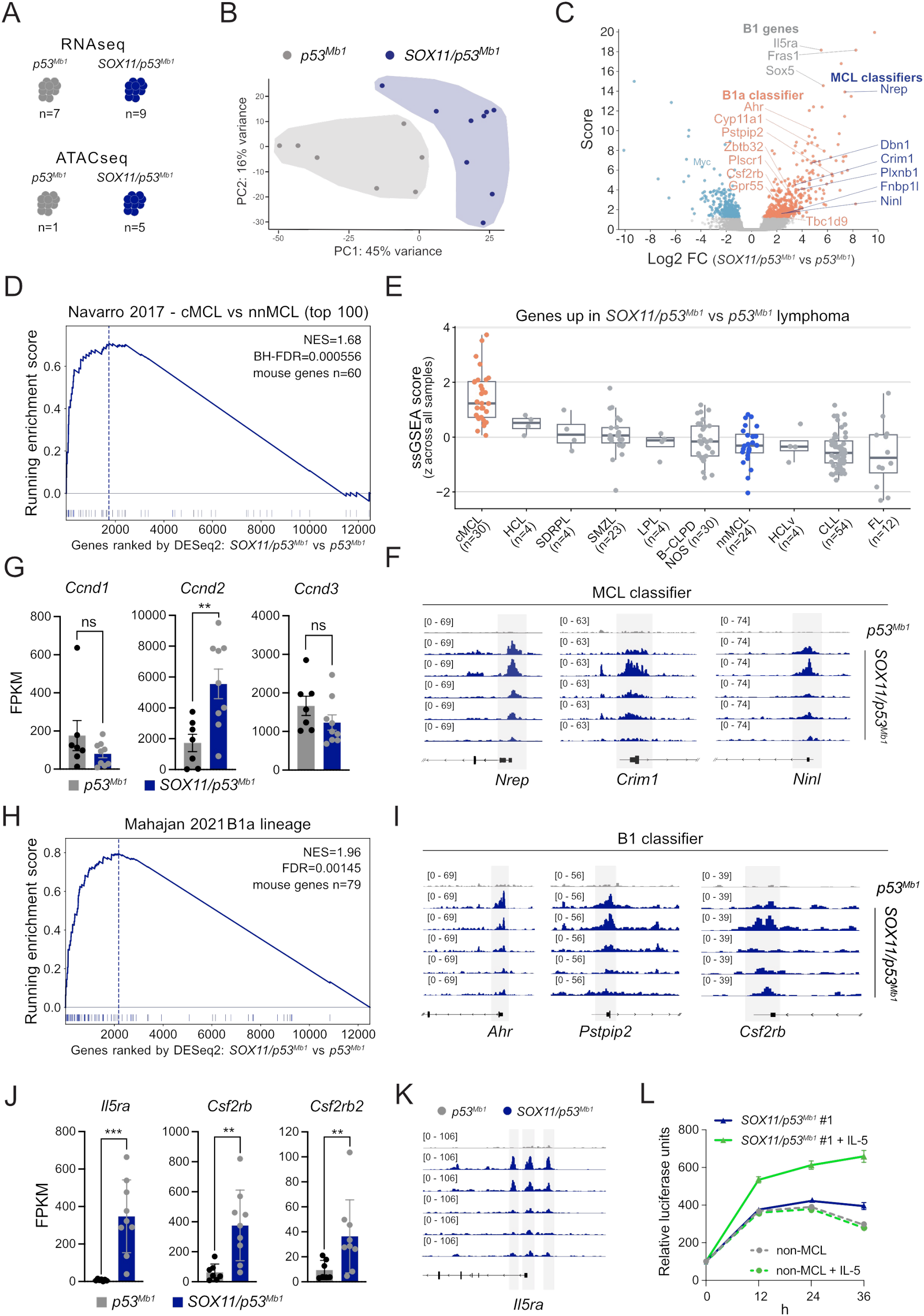
SOX11-driven MCL-like lymphoma are enriched for MCL/B1a-associated transcriptional programs. **(A)** Schematic illustrating the number of *p53^Mb1^* and *SOX11/p53^Mb1^* lymphoma samples analyzed by RNA sequencing (RNAseq) and assay for transposase-accessible chromatin (ATAC) sequencing. **(B)** Principle component analysis (PCA) of RNAseq data from 9 MCL-like *SOX11/p53^Mb1^* and 7 non MCL-like *p53^Mb1^* lymphomas. **(C)** Volcano plot showing 411 upregulated (orange) and 285 downregulated genes (blue) in the *SOX11/p53^Mb1^* versus *p53^Mb1^* lymphomas. Log2 fold difference is plotted in X-axis and score is present on Y-axis. Significantly upregulated genes associated with MCL classifiers ^55,56^, B1 cells ^59^, and a B1 classifier ^60^ are highlighted in blue, grey and orange, respectively. **(D)** Gene set enrichment analysis (GSEA) was performed using the complete *SOX11/p53^Mb1^*-versus-*p53^Mb1^* transcriptome, preranked by the DESeq2 Wald statistic, and the top 100 genes associated with conventional MCL (cMCL) versus non-nodal MCL (nnMCL), independently derived from primary MCL samples in the GSE79196 cohort^55^. Of these 1000 gens, 60 had conserved mouse counterparts represented in the transcriptome. The cMCL signature was significantly enrichment toward the *SOX11/p53^Mb1^* end of the ranked transcriptome (ES = 0.708, *P* = 4.45 × 10⁻⁴). Vertical ticks indicate the positions of individual signature genes within the ranked *SOX11/p53^Mb1^*-versus-*p53^Mb1^* gene list, and the enrichment curve represents the running enrichment score. **(E)** ssGSEA enrichment of a murine *SOX11/p53^Mb1^*-versus-*p53^Mb1^* gene signature across human B cell malignancies. Human orthologues of positively SOX11-associated genes were then scored by ssGSEA in purified peripheral-blood leukemic B cells (GSE79196; n = 189). Across all ten entities, cMCL scores highest. Statistical analysis between cMCL and each of the other B cell lymphoma subtypes was performed using a two-sided Wilcoxon test: *p* = 0.019 vs HCL, *p* = 0.017 vs SDRPL; *p* < 0.0001 vs all remaining subtypes). Each dot represents one patient; boxes show median and IQR. cMCL: conventional mantle cell lymphoma, FL: follicular lymphoma, CLL: chronic lymphocytic leukemia, nnMCL: non-nodal mantle cell lymphoma, B-CLPD: B cell chronic lymphoproliferative disorder, SMZL: splenic marginal zone lymphoma, HCL: hairy cell leukemia, LPL: lymphoplasmacytic lymphoma, SDRPL: splenic diffuse red pulp small B cell lymphoma, HCLv: hairy cell leukemia variant. **(F)** Integral genome browser plots for assay for transposase-accessible chromatin (ATAC) sequencing of one *p53^Mb1^* (grey) and five *SOX11/p53^Mb1^* lymphomas (blue). The gene is listed below, with its structure is depicted in black. A grey box highlights the regulatory regions, including the transcription start site. **(F)** Bar graph illustrating RNAseq data for genes encoding the three members of the D-type cyclin family. FPKM: fragments per kilobase of transcript per million mapped reads. A Mann-Withney test was performed to calculate statistical difference between *SOX11/p53^Mb1^* and *p53^Mb1^* lymphomas. **, *p* = 0.0079. ns: not significant. Error bars denote SEM. **(G)** Preranked GSEA was performed as in C using the B1a lineage-associated transcriptional signature reported by Mahajan et al.^58^ 79 of 82 signature genes represented in the ranked transcriptome, which showed strong enrichment toward the *SOX11/p53^Mb1^* end of the ranked transcriptome (permutation P = 2.9 × 10⁻⁴). **(H)** ATAC-sequencing was performed as in E for representative MCL classifier genes^55,56^ significantly upregulated in *SOX11/p53^Mb1^* lymphomas. **(I)** ssGSEA enrichment of a murine PerC B1 SOX11-induced gene signature across human B cell malignancies. A SOX11-associated gene programme was derived from murine peritoneal B1 cell CITE-seq data by contrasting *SOX11^CD2^* (clusters 0, 1, 5) versus control (clusters 3, 4) cells (padj < 0.05, |log₂FC| > 0.5, expressed in >10% of cells; SOX11 and Ig genes excluded). Human orthologues of positively SOX11-associated genes were then scored by ssGSEA in purified peripheral-blood leukemic B cells (GSE79196; n = 189). Across all ten entities, cMCL scores highest (Wilcoxon p = 0.010 vs FL; p < 0.004 vs all others). Each dot represents one patient; boxes show median and IQR. cMCL: conventional mantle cell lymphoma, FL: follicular lymphoma, CLL: chronic lymphocytic leukemia, nnMCL: non-nodal mantle cell lymphoma, B-CLPD: B cell chronic lymphoproliferative disorder, SMZL: splenic marginal zone lymphoma, HCL: hairy cell leukemia, LPL: lymphoplasmacytic lymphoma, SDRPL: splenic diffuse red pulp small B cell lymphoma, HCLv: hairy cell leukemia variant. **(J)** Bar graph illustrating RNA-seq expression of genes encoding the IL-5 receptor complex. FPKM: fragments per kilobase of transcript per million mapped reads. A Mann-Withney test was performed to calculate staticical difference between *SOX11/p53^Mb1^* and *p53^Mb1^* lymphomas. ***, *p* = 0.0002; ** (*Csf2rb*), *p* = 0.0021; ** (*Csf2rb2*), *p* = 0.0052. Error bars denote SEM. **(K)** ATAC-seq profiles across the *Il5ra* locus. **(L)** Growth kinetics, measured by ATP-dependent luminescence, of cyclin D2-driven non-MCL^11^ or *SOX11/p53^Mb1^* #1 lymphoma, cultured ex vivo with or without 25 ng/ml murine IL-5 for 36h. Error bars denote SD.

Given genetic activation of D-type cyclins is a key feature of human MCL^28,29,31^, we assessed the expression of D-type cyclins in SOX11-driven murine MCL-like lymphoma. A marked upregulation of *Ccnd2* (encoding cyclin D2) and increased chromatin accessibility at *Ccnd2* locus was observed in *SOX11/p53^Mb1^* lymphomas compared to *p53^Mb1^* lymphomas (Fig. 4G, Fig. S6C). Interestingly, cyclin D2 is highly expressed in B1-cells and is required for their development^11,57^, while B1a cells represent the cell-of-origin of cyclin D2-driven MCL-like lymphoma in mice^11^. GSEA revealed strong enrichment of the B1a lineage-associated transcriptional signatures defined by Mahajan et al. ^58^ or Mabbott and Gray ^59^ in *SOX11/p53^Mb1^* compared with *p53^Mb1^* cells (Fig. 4H and Fig. S6D). Consistent with a B1-like transcriptional identity, 8 of the 14 genes comprising a previously defined B1-cell classifier ^60^, including *Ahr, Pstpip2* and *Csf2rb*, were significantly upregulated in *SOX11/p53^Mb1^* lymphomas, and exhibited increased chromatin accessibility, whereas none of the 14 B2-cell classifier genes ^60^ were increased (Fig. 4I Fig. S6E).

We next asked whether the transcriptional program induced by SOX11 in pre-lymphomatous B1 cells is also reflected in human MCL. To address this, we leveraged our PerC scRNA-seq data to define a gene expression signature consisting of genes upregulated in B1 cells from *SOX11^CD2^* mice relative to controls and assessed its enrichment across human B cell lymphoma subtypes. Notably, conventional MCL emerged as the top-ranked lymphoma subtype, indicating that the transcriptional program established by SOX11 in murine B1 cells is preferentially active in human SOX11⁺ MCL (Fig. S6F). Conversely, GSEA using published transcriptional signatures distinguishing conventional MCL cell lines from other B cell lymphoma cell lines^61^, together with published B1- and B2-cell signatures^58–60^, revealed preferential enrichment of B1-associated, but not B2-associated, transcriptional programs in conventional MCL (Fig. S6G). Of note, CLL-associated signatures were also enriched for B1-cell transcriptional features, consistent with previous evidence implicating B1-cells as a potential cell of origin of murine CLL^10^ (Fig. S6F).

Strikingly, the B1 classifier gene *Csf2rb* encodes the common β signaling chain of the IL-5 receptor complex, while *Il5ra*, encoding the IL-5 receptor α-chain, was among the most significantly upregulated genes (Fig. 4C). Indeed, all components of the IL-5 receptor complex were upregulated in *SOX11/p53^Mb1^* lymphomas, consistent with their enhanced *ex vivo* growth in response to IL-5 supplementation (Fig. 4J-L; Fig. S6H). Furthermore, *SOX11/p53^Mb1^* lymphomas exhibited enhanced BCR signaling and increased sensitivity to BTK inhibition (Fig. S6I–J). Collectively, these findings demonstrate that SOX11 establishes a permissive chromatin landscape that promotes both MCL- and B1-like transcriptional programs.

### SOX11-induced expansion of B1a cells but not MZB is dependent on MALT1 protease activity

Because innate-like B1a and MZB cells in mice are known to depend on MALT1 protease activity for their development and maintenance^62–65^, we investigated whether the SOX11-induced expansion of B1a and MZB populations could be targeted by genetically disrupting MALT1 protease function. To this end, we crossed mice carrying either a conditional *Malt1* knockout allele (*Malt1^fl/fl^*), or a protease-dead *Malt1* allele (*Malt1^PD/fl^*), which selectively abolishes MALT1 protease activity, with *p53^Mb1^* or *SOX11/p53^Mb1^* mice (Fig. 5A,B). In both genetic models, loss of MALT1 protease activity reversed the SOX11-induced increase in spleen-to-body-weight ratio and PerC cellularity (Fig. 5C). Consistent with previous reports^62–65^, genetic ablation of MALT1 protease activity reduced B1-cell frequencies across multiple organs in *p53^Mb1^* mice (Fig. 5D,E). Importantly, both complete deletion of *Malt1* and expression of protease-dead MALT1 completely abrogated the SOX11-induced expansion of B1 cells in the PerC, BM, peripheral blood (PB), and spleen (Fig. 5D,E and Fig. S7A,B). Surprisingly, an expansion of MZB was observed in SOX11-overexpressing mice lacking either MALT1 expression or its protease activity, suggesting that MZB cell accumulation may be favored by the loss of MALT1 protease activity in the context of SOX11 overexpression. Collectively, these findings demonstrate that the two SOX11-induced innate-like populations, B1 and MZB cells, have a differential requirement for MALT1 protease activity.

**Figure 5.**
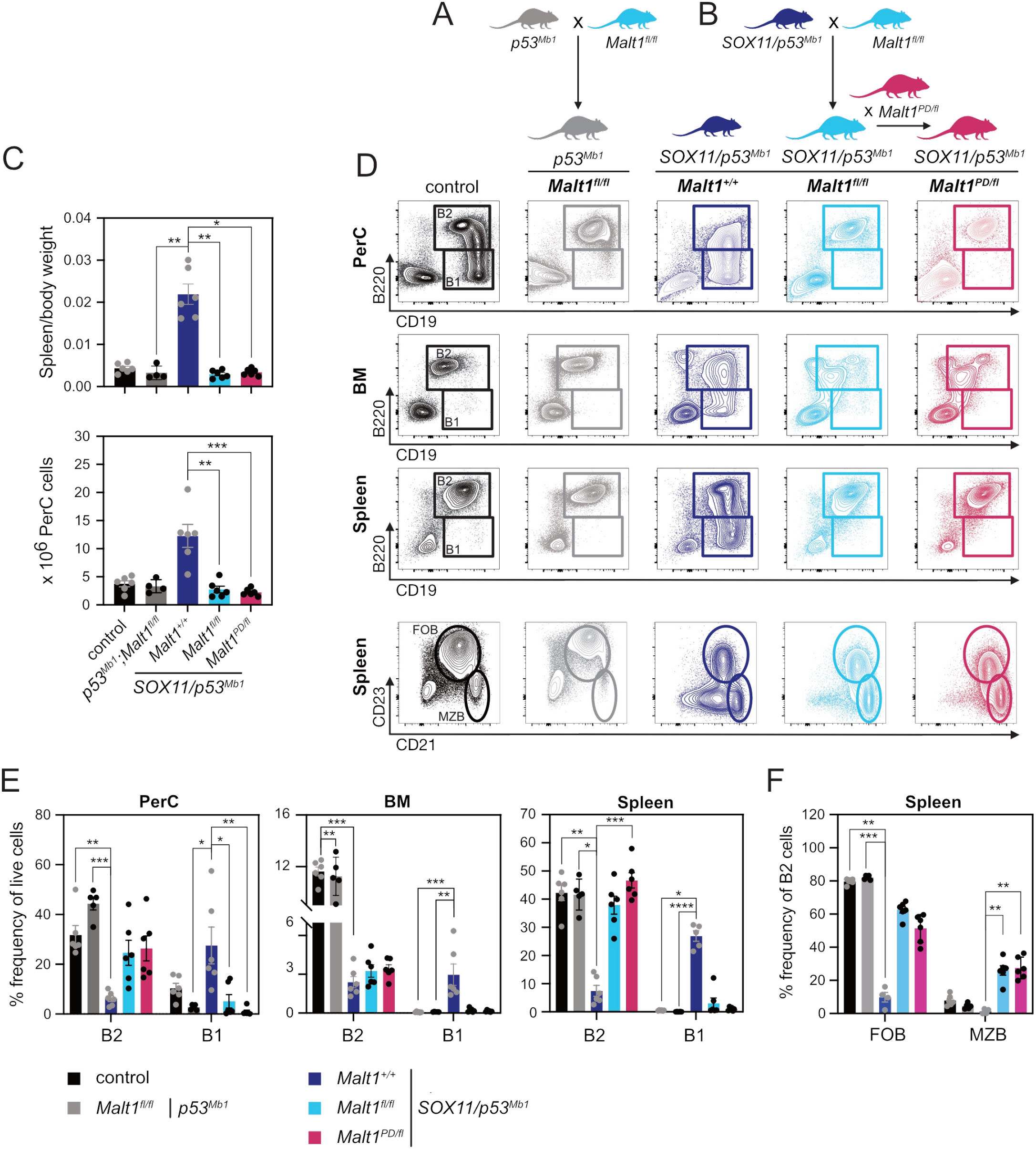
SOX11-induced expansion of B1a cells, but not MZB cells, requires MALT1 protease activity. **(A-B)** Breeding scheme to cross conditional *Malt1* knockout (*Malt1^fl/fl^*) or constitutive protease-dead MALT1 (PD; *Malt1^PD^*) mice to *p53^Mb1^* or *SOX11/p53^Mb1^* mice to obtain *p53^fl/fl^*;*Malt1^fl/fl^*;*Mb1-Cre^tg/+^* (*p53^Mb1^; Malt1^fl/fl^*)(A) or *SOX11^tg/tg^;p53^fl/fl^*;*Mb1-Cre^tg/+^* (*SOX11/p53^Mb1^*) mice with either wild-type (*Malt1^+l+^*), conditional knock-out of *Malt1* (*Malt1^fl/fl^*), or expression of PD MALT1 (*Malt1^PD/fl^*) (B). **(C)** Bar graphs showing the spleen-to-body ratio (top) and total amount of peritoneal cavity (PerC) cells (bottom) in mice with the indicated genotypes. Statistical significance was assessed using an Kruskal-Wallis test followed by Dunn’s multiple comparisons test. Overall Kruskal-Wallis *p* values were ** *p* = 0.0019 (spleen-to-body ratio), ** *p* = 0.0022 (total amount of PerC cells). Dunn-adjusted *p* values for pairwise comparisons between *SOX11/p53^Mb1^; Malt1^+/+^* and each of the other groups were as follows: Top, ** *p* = 0.0064 (*p53^Mb1^;Malt1^fl/fl^* vs *SOX11/p53^Mb1^;Malt1^+/+^*), ** *p* = 0.0011 (*SOX11/p53^Mb1^;Malt1^fl/fl^* vs *SOX11/p53^Mb1^; Malt1^+/+^*), * *p* = 0.0160; bottom, ** *p* = 0.0053, *** *p* = 0.0006. All other comparisons were not significant (*p* > 0.05). **(D)** Flow cytometric analysis of PerC, bone-marrow (BM), or spleen cells from 10-week-old control, *p53^Mb1^; Malt1^fl/fl^*, *or SOX11/p53^Mb1^* mice with *Malt1^+l+^*, *Malt1^fl/fl^*, *Malt1^PD/fl^*. B2 (CD19^+^B220^+^) or B1 (CD19^+^B220^-^) populations were pregated for single live CD45^+^ cells. Folicular B cells (FOB) and Marginal zone B (MZB) cells were pregated single live CD45^+^ B2 cells. **(E-F)** Bar graphs showing the frequencies of B2 and B1 cells (E, plotted as the frequency of live cells) in the PerC, BM and spleen, or the frequency of FOBs and MZBs (F, plotted as the frequency of B2 cells) in spleen, as determined by flow cytometric analysis shown in panel D. Each dot represents a different tumor. Error bars depict SEM. Statistical significance was assessed using an Kruskal-Wallis test followed by Dunn’s multiple comparisons test. **(E)** Overall Kruskal-Wallis *p* values were *** *p* = 0.0007 (PerC; B2), *** *p* = 0.0006 (PerC; B1), *** *p* = 0.0003 (BM; B2), *** *p* = 0.0008 (BM; B1), * *p* = 0.0246 (Spleen; B2), *** *p* = 0.0003 (Spleen; B1). Dunn-adjusted *p* values for pairwise comparisons between *SOX11/p53^Mb1^; Malt1^+/+^* and each of the other groups were as follows: B2 (PerC), ** *p* = 0.0091, *** *p* = 0.0001; B1 (PerC), * *p* = 0.0321 (*p53^Mb1^;Malt1^fl/fl^* vs *SOX11/p53^Mb1^;Malt1^+/+^*), * *p* = 0.0158 (*SOX11/p53^Mb1^;Malt1^fl/fl^* vs *SOX11/p53^Mb1^; Malt1^+/+^*), *** *p* = 0.0002; B2 (BM), ** *p* = 0.0034, *** *p* = 0.0006; B1 (BM), ** *p* = 0.0058, *** *p* = 0.0003; B2 (spleen), * *p* = 0.0250, ** *p* = 0.0073, *** *p* = 0.0008; B1 (spleen), * *p* = 0.0122; **** *p* < 0.0001. **(F)** Overall Kruskal–Wallis *p* values were **** *p* < 0.0001 for FOBs and *** *p* = 0.0002 for MZBs. Dunn-adjusted *p* values for pairwise comparisons between *SOX11/p53^Mb1^; Malt1^+/+^* and each of the other groups were as follows: FOB, *** *p* = 0.0002 and ** *p* = 0.0021; MZB, *** *p* = 0.0001. All other comparisons were not significant (*p* > 0.05).

### SOX11-induced MCL/B1a-like lymphoma development is dependent on MALT1 protease activity

Given that SOX11 drives B1-cell expansion and that these B1-cells are dependent on MALT1 protease activity (Fig. 3), we next investigated the contribution of MALT1 protease activity to the development of MCL/B1a-like lymphoma. To this end, lymphoma development was monitored in *p53^Mb1^* mice and *SOX11/p53^Mb1^* mice carrying *Malt1^+/+^*, *Malt1^fl/fl^* or *Malt1^PD/fl^* alleles. Genetic impairment of MALT1 expression or protease activity significantly delayed the formation of B cell lymphomas (Fig. 6A). Accordingly, *SOX11/p53^Mb1^* mice with *Malt1^fl/fl^* or *Malt1^PD/fl^* showed prolonged median survival of 229 and 200 days, respectively, compared with 165 days for *SOX11/p53^Mb1^* mice with *Malt1^+/+^*. A similar delay was observed when cumulative incidence of MCL/B1a-like lymphoma was assessed across the different genotypes (Fig. 6B). Immunophenotypic analysis of lymphomas arising despite MALT1 perturbation revealed predominantly B2-like or CD5-negative CD19^+^B220^low^ phenotypes (Fig. 6C). Notably, PCR analysis revealed a strong selection for non-recombined floxed *Malt1* alleles (data not shown), resulting in incomplete MALT1 loss or preservation of MALT1 protease activity in approximately half of the tumors analyzed (Fig. S8). This escape from genetic MALT1 perturbation indicates a selective pressure to retain MALT1 function during lymphomagenesis and likely explains, at least in part, the intermediate survival benefit compared to the *SOX11/p53^Mb1^;Malt1^+/+^* cohort.

**Figure 6.**
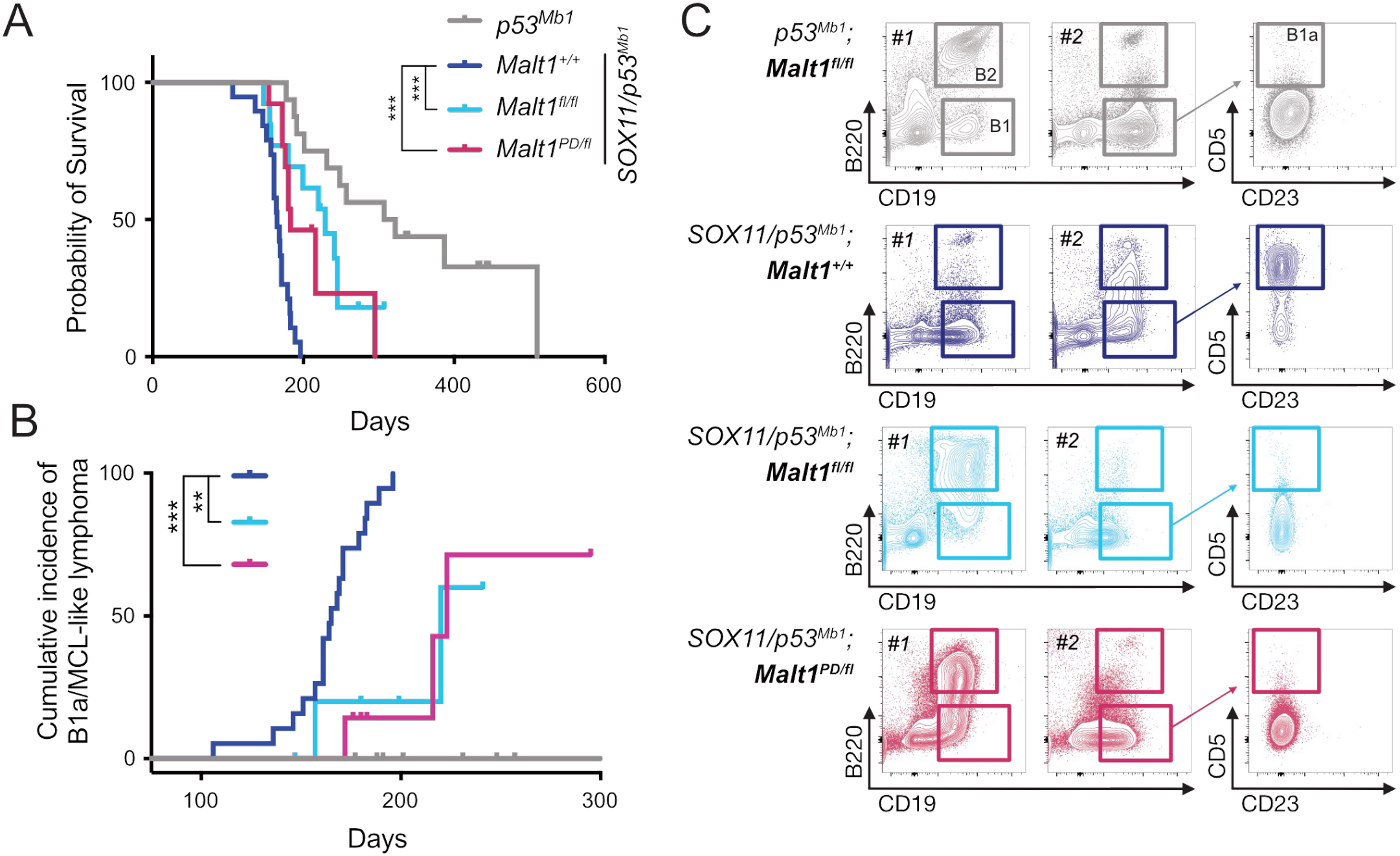
SOX11-driven MCL/B1a-like lymphoma formation is dependent on protease MALT1 activity. **(A-B)** Kaplan-Meier survival curve (A) and cumulative incidence of MCL/B1a-like lymphoma formation (B) of *p53^Mb1^* mice (n = 16) or *SOX11/p53^Mb1^* mice that feature *Malt1^+/+^* (n = 19), *Malt1^fl/fl^,* (n = 14) or *Malt1^PD/fl^* (n = 14). A log-rank (Mantel-Cox) test was used to compare the *Malt1^+/+^* and *Malt1^fl/fl^* curves and *Malt1^+/+^* and *Malt1^PD/fl^* curves and showed significant differences: A, *** *p* 0.002; B,. **(C)** Flow cytometric analysis of lymphomas formed in *p53^Mb1^;Malt1^fl/fl^* mice *or SOX11/p53^Mb1^* mice with *Malt1^+l+^*, *Malt1^fl/fl^* or *Malt1^PD/fl^*. B2 (CD19^+^B220^+^), B1 (CD19^+^B220^-^) or B1a (CD19^+^B220^-^CD5^+^CD23^-^) populations were pregated for single live CD45^+^ cells. ** p < 0.01, *** p-value: < 0.001. Each dot represents a different mouse. Error bars denote SEM.

Remarkably, combined *SOX11* and *Ccnd2* overexpression in p53-deficient B cells induced B1a/MCL-like lymphomas characterized by biased PtC-binding BCRs, enhanced BCR signaling (pBTK-Y223), and robust MALT1 protease activity (Fig. S9A-D). We therefore asked whether genetic ablation of *Malt1* could prevent the development of B1a/MCL lymphomas in *Ccnd2/SOX11/p53^Mb1^* mice. To address this, conditional *Malt1* knockout mice alleles were introduced into the *Ccnd2/SOX11/p53^Mb1^* mice model (Fig. S9E). The resulting *Ccnd2^tg/+^;SOX11^tg/+^;p53^fl/fl^;Malt1^fl/fl^;Mb1-Cre^tg/+^* (hereafter named *Ccnd2/SOX11/p53/Malt1^Mb1^*) mice showed significantly delayed lymphoma development compared with *Ccnd2/SOX11/p53^Mb1^* mice (Fig. S9F). Strikingly, none of the tumors arising in *Ccnd2/SOX11/p53/Malt1^Mb1^* mice exhibited a B1a/MCL-like phenotype. Instead, all tumours displayed B2-like or CD19^+^B220^low^CD23^+^ immunophenotypes (Fig. S9G). Overall, *Ccnd2/SOX11/p53^Mb1^* lymphomas have high MALT protease activity and knockout of MALT1 prevents the formation of B1a/MCL-like lymphomas in these mice. Collectively, these findings demonstrate that *Ccnd2/SOX11/p53Mb1* lymphomas are characterized by high MALT1 protease activity and that genetic ablation of *Malt1* not only delays lymphomagenesis but selectively prevents the emergence of the B1a/MCL-like lymphoma phenotype. Together, these findings demonstrate that SOX11-induced B1/B1a MCL-like lymphomagenesis is dependent on MALT1 protease activity.

### SOX11 promotes B1a/MCL-like lymphoma development through fetal B cells transformation, altered adult B cell development, and reprogramming of mature B cells subsets

Given that B1 cells originate in the fetal liver during embryonic development and that SOX11 promotes B1-cell generation, we investigated whether SOX11-induced fetal B cells could serve as the cells of origin of B1a/MCL-like lymphomas. To this end, immature CD19^+^ fetal liver (FL) cells from control and *SOX11/p53^Mb1^* E17.5 embryos were transplanted in immunodeficient NSG recipients (Fig. 7A). Analysis of fetal liver cells prior to transplantation revealed that SOX11 expression, as indicated by eGFP levels, induces a marked shift from CD19^+^B220^+^ B2 cells to CD19^+^B220^-^ B1 cells (Fig. S10A,B). This indicates that SOX11 is causing a bias in embryonic B cell lymphogenesis towards B1 cells. Following transplantation, eGFP^+^ SOX11 expressing FL cells readily expanded in peripheral blood, which coincided with a progressive increase in circulating B1 cells (Fig. 7B,C). Longitudal monitoring further showed that all recipient mice, each transplanted with an independent FL sample, eventually developed lymphoma with a median survival of 96 days (Fig. 7D). Detailed immunophenotyping demonstrated that these lymphomas were uniformly CD19^+^B220^-^ CD5^+^CD23^-^IgM^+^IgD^+^, resembling B1a/MCL-like lymphoma arising spontaneously in *SOX11/p53^Mb1^* mice (Fig. 7E and Fig. S10C,D). These findings demonstrate that SOX11 overexpression in fetal lymphocytes, induces a lineage switch to B1 cells, which transform *in vivo* to drive the formation of B1a/MCL-like lymphomas. These transplantation experiments are in line with results from our previously published cyclin D2-driven murine MCL model ^11^, and provide evidence that the B1a cells are the cell-of-origin of MCL-like lymphomas in mice.

**Figure 7.**
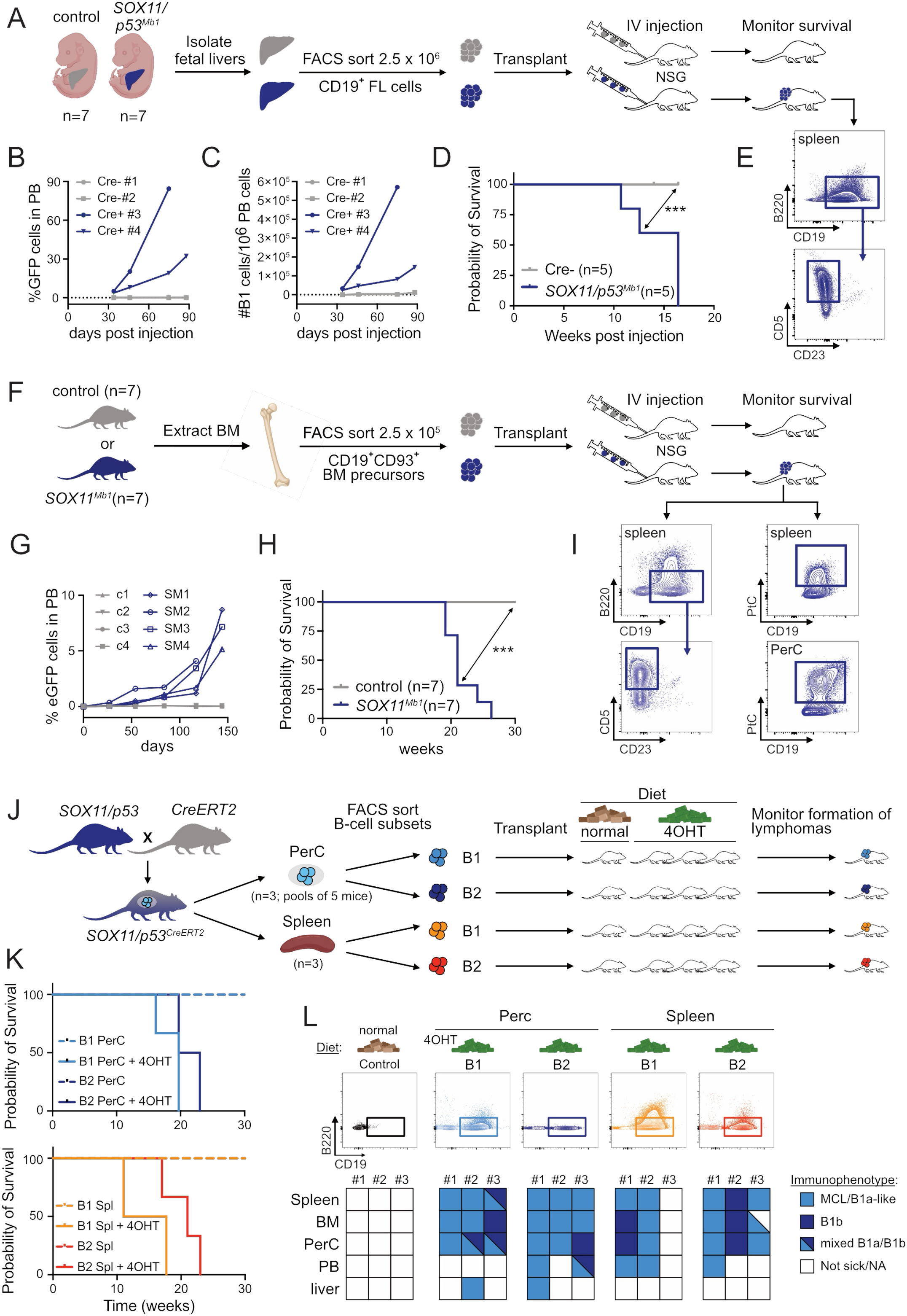
Transplantation of fetal liver B cells, adult bone marrow B cell progenitors, and mature B cell subsets reveals distinct developmental routes to SOX11-driven B1a/MCL-like lymphomas. **(A)** Schematic overview of CD19^+^ fetal liver (FL) transplantation experiment. In brief, 2.5 x 10^5^ CD19^+^ FL cells were sorted by fluorescence-activated cell sorting (FACS) from *SOX11/p53^Mb1^* (n=3) and Cre-negative littermate control (n=3) and mice, and were transplanted by intravenous (IV) tail vein injection into 14 immunocompromised nonobese diabetic/severe compromised immunodeficiency *γ* (NSG) mice (one mouse/donor), that were monitored for lymphoma formation. **(B-C)** Graph showing the percentage of eGFP-positive (B) and B1 cells (G), pregated on single live CD45^+^ cells, over time, in the peripheral blood (PB) of NSG mice that were transplanted with either Cre-negative control (n=2, Cre- #1 and #2) or with SOX11-expressing (n=2, *SOX11/p53^Mb1^*, Cre+ #1 and #2) FL cells. **(D)** Kaplan-Meier survival curve of NSG mice that were transplanted with CD19^+^ FL cells from control (n=5) and *SOX11/p53^Mb1^* (n=5) embryos. In the graph the data of two experiments with two and three mice per group, respectively, were pooled. A log-rank (Mantel-Cox) test was used to compare curves from control and *SOX11/p53^Mb1^* transplants and showed a significant difference (*** *p* = 0.0003). **(E)** Representative images of flow cytometric analysis of control spleen (transplanted with Cre-negative CD19^+^ FL cells) and a spleen from NSG mice that were transplanted with CD19^+^ FL cells from *SOX11/p53^Mb1^* embryos. Cells were pregated for single live CD45^+^ cells and analysed for B cell markers B220 and CD19 (to separate B1 and B2 cells) and for CD5 and CD23 (to define B1a cells). **(F)** Schematic overview of the CD19^+^CD93^+^ BM transplantation experiment. From BM of control (n=7) and *SOX11^Mb1^* (n=7) mice, 2.5 x 10^5^ CD19^+^CD93^+^ BM cells were isolated by fluorescence-activated cell sorting (FACS), and were transplanted by intravenous (IV) tail vein injection into immunocompromised 14 NSG mice (one mouse/donor), that were monitored for lymphoma formation. **(G-I)** Graph showing the frequency of eGFP-positive cells in the PB (G) and Kaplan-Meier survival curve (H), representative flow cytometric analysis of spleen and PerC (I) of NSG mice that were transplanted with CD19^+^CD93^+^ BM cells from control and *SOX11^Mb1^* mice. In (H), C1–C4 and SM1–SM4 represent individual control and *SOX11^Mb1^* mice, respectively. Survival analysis included seven mice per group. (G) A log-rank (Mantel-Cox) test was used to compare curves from control and *SOX11^Mb1^* transplants and showed a significant difference (*** p-value: 0.0001). (I) Cells were pregated on live, single CD45^+^ cells and analysed for B220 and CD19 expression to distinguish B1 and B2 cells, CD5 and CD23 expression to further define B1a and B1b populations, and binding to fluorescent PtC-containing liposomes to assess PtC reactivity. Comprehensive flow cytometric analyses and quantification are shown in Fig. S12B–E. **(J)** Scheme showing the breeding of *SOX11^tg/+^;p53^fl/fl^;R26-CreERT2^tg/+^* (*SOX11/p53^CreERT2^*) mice. From these mice, B1 (CD19^+^B220^-^CD43^+^), B2 (CD19^+^B220^+^CD43^-^) were isolated by fluorescence-activated cell sorting (FACs) from either three independent pools of peritoneal cavity (PerC) cells (each pool consists of PerC cells from five mice) or three spleens. The sorted B cells were transplanted intravenously in five immunocompromised nonobese diabetic/severe combined immunodeficiency γ (NSG) mice, of which two received normal diet and three received 4-hydroxytamoxifen (4OHT)-containing diet. **(K)** Kaplan-Meier survival curve of NSG mice that were transplanted with *SOX11/p53^CreERT2^* B cell subsets from PerC (top) and spleen (bottom) and were given 4OHT-containing food or not. A log-rank (Mantel-Cox) test was used to compare the obtained curves. None of the curve comparisons were statistically significant. **(L)** Representative flow cytometric analysis of control cells and lymphomas isolated from NSG mice transplanted with PerC- or spleen-derived B1 or B2 cells from control or *SOX11/p53^CreERT2^* mice. Cells were pregated for single live CD45+ cells and analysed for B cell markers B220 and CD19 (to separate B1 and B2 cells). A more detailed immunophenotypic characterization is provided in Fig. S13C. The heatmap summarizes the immunophenotypic profiles of lymphomas from individual mice (columns) across different anatomical sites (rows).

### SOX11 redirects B2-cell progenitors toward a B1a fate and drives MCL-like lymphomagenesis

We next investigated whether SOX11 expression affects early B2-cell differentiation in the BM. To define the consequences of SOX11 expression on B2-cell development, we re-analyzed our BM progenitors scRNA-seq and CITE-seq datasets (Fig. 11A). In wild-type BM, B cell development followed the expected stepwise trajectory from CLP-like progenitors through pro-B and large pre-B cells, including a prominent G2/M-cycling population, and ultimately toward late transitional and follicular B cell states. SOX11 expression profoundly altered this developmental trajectory, characterized by a marked expansion of the pro-B/early pre-B compartment, depletion of the large pre-B cell population, and a shift in cycling cells from a predominantly G2/M toward a G1/S transcriptional state, indicative of altered cell-cycle progression. Strikingly, the SOX11-driven trajectory culminated in cell states largely absent from wild-type BM, including an IgG2b-switched plasma-cell population. This was accompanied by loss of the canonical follicular B cell marker *Fcer2a*/CD23 and the emergence of MHC-II-high, NF-κB-active mature B cell states. Together, these findings indicate that SOX11 disrupts canonical B2-cell differentiation at an early developmental stage and redirects B cell progenitors toward aberrant activated and antibody-secreting cell states. To further characterize the SOX11-induced pro-B cell expansion, we performed differential gene expression analysis comparing SOX11-induced pro-B cells with their closest corresponding wild-type population, the pre-B cell subsets. SOX11-induced pro-B cells were enriched for transcriptional programs associated with V(D)J recombination, early B cell commitment, and IL-7-dependent B cell survival, whereas pathways related to antigen presentation were downregulated (Fig. S11B). Adult-to-fetal B cell lymphomagenesis has previously been shown to be driven by Lin28b through the establishment of a distinct transcriptional network in B cell progenitors, including pro-B cells^8^. However, this transcriptional program was not activated in SOX11-expressing pro-B cells, suggesting that SOX11 promotes B1 lymphomagenesis through a parallel pathway (Fig. S11C). Notably, among the components of the Lin28b transcriptional program, only *Arid3a* was significantly expressed in B1a/MCL-like lymphomas (Fig. S11C), raising the possibility that SOX11 induces *Arid3a* expression independently of Lin28b.

To determine whether these B2 cell progenitors contributed to lymphoma formation, we performed transplantation experiments from sorted immature CD19^+^CD93^+^ BM cells from control and *SOX11^Mb1^* mice in immunodeficient NSG mice (Fig. 7F). The engraftment and *in vivo* expansion of these cells was followed up over time, by tracking the percentage eGFP-positive cells in peripheral blood (PB). GFP+ cell percentage reached 4-9% at time of sacrifice (Fig. 7G). All NSG mice that were transplanted with CD19^+^CD93^+^ BM cells from *SOX11^Mb1^* mice developed lymphomas with a median survival of 21 weeks, while none of control NSGs developed hematological malignancies (Fig. 7H). Recipient mice that received SOX11 expressing BM transplants developed splenomegaly and showed an increase in splenic and PerC cells (Fig. S12A). The immunophenotype of the obtained lymphomas was CD19^+^B220^low^CD5^+^CD23^-^, reminiscent of a B1a/MCL-like lymphoma (Fig. 7I and Fig. S12B,C). The BCR repertoire of these lymphomas was biased to phosphatidylcholine (PtC)-binding (Fig. S12D,E). In conclusion, SOX11 overexpression in immature B cell progenitors transform them to B1a/MCL-like lymphomas upon transplantation.

### Induced SOX11 expression can reprogram B cell subsets towards B1/MCL-like cells

We next investigated whether SOX11 induction in mature B cell subsets can induce a lineage switch towards B1a/MCL like cells. To address this, we crossed *SOX11/p53* mice to a tamoxifen-inducible *R26-CreERT2^tg/+^* mice^66^, to obtain *SOX11^tg/+^;p53^fl/fl^;R26-CreERT2^tg/+^* (hereafter named *SOX11/p53^CreERT2^*) mice. We isolated different B cell subsets from spleen and PerC (see Fig. S13A for gating strategy) followed by their transplantation in immunocompromised NSG mice, which were given either 4-hydroxytamoxifen (4OHT) in the diet or not (Fig. 7J). We longitudinally monitored GFP levels in these mice over time (Fig. S13B,C) as a surrogate measure of donor cell expansion, and monitored the survival of 4OHT-treated and control mice (Fig. 7K). None of the control mice developed lymphomas. In contrast, most 4OHT-treated animals that were injected with *SOX11/p53^CreERT2^* B cells did develop B cell malignancies (Fig. 7K). Flow cytometric analysis of the obtained lymphomas showed that all tested B2 cell subsets, could be reprogrammed back to a B1a/MCL-like cells (Fig. 7L, Fig. S13D). Similar results were obtained when tamoxifen was administered *ex vivo*, followed by sorting of B cell subsets and transplantation in immunocompromised mice (Fig. S14). In conclusion, our results indicate that SOX11 activation in differentiated B2-subsets can induce a lineage switch towards B1a/MCL-like cells.

## Discussion

The immune system comprises innate immune cells, which rely on germline-encoded recognition mechanisms, and adaptive lymphocytes, which generate highly diverse antigen receptors through somatic recombination and undergo clonal selection to establish antigen-specific, long-lasting immune responses. Although lymphocytes with strong self-reactivity are generally eliminated or functionally silenced during development, certain innate-like lymphocyte populations retain self-reactive antigen receptors that can support tonic or self-antigen-driven signaling, contributing to their proliferation and self-renewal^2,67^. Here, we identify SOX11 as a master regulator of a developmental switch from conventional adaptive to innate-like lymphocyte programs. SOX11 suppresses developmental pathways giving rise to conventional CD4⁺ and CD8⁺ T cells and follicular B cells (FOBs), while promoting innate-like lineages, including γδ T cells, marginal zone B cells (MZBs), and B1 cells. Importantly, we further implicate these expanded innate-like lymphocyte populations as potential cells of origin for aggressive hematological malignancies, including mantle cell lymphoma (this study) and LMO2-driven γδ-like T-cell acute lymphoblastic leukemia (Almeida A. et al.). Together, our findings establish SOX11 as a key determinant of innate-like lymphocyte identity and demonstrate that developmental reprogramming toward self-renewing, antigen-responsive innate-like immune states can create a cellular context permissive for malignant transformation.

While the transition from adult to fetal-like B cell developmental programs has been extensively characterized and is largely governed by LIN28B^7^, the mechanisms driving the shift from conventional adaptive B2-cell development toward innate-like B1-cell differentiation remain poorly understood. Although expansion of the B1-cell compartment is a shared feature of LIN28B and SOX11 overexpression, these effects appear to be mediated by distinct molecular pathways, as the LIN28B-associated transcriptional program is not activated in SOX11-expressing B cell progenitors. Notably, innate-like B cell populations, including B1a and MZB cells, depend on BCR-mediated NF-κB signaling through the CARD11–BCL10–MALT1 complex and MALT1 protease activity^63,68^. Accordingly, mice expressing protease-dead MALT1 exhibit a profound reduction in both B1 and MZB cells^62,64,65,69^, two populations promoted by SOX11. Surprisingly, our genetic studies revealed a differential requirement for MALT1 protease activity in SOX11-driven innate-like B cell development. Whereas SOX11-induced B1-cell expansion remained strongly dependent on MALT1 protease activity, MZB cell expansion was largely preserved despite its inactivation. These findings suggest that SOX11 does not impose a uniform innate-like B cell program but instead engages lineage-specific regulatory networks. Whereas SOX11-driven B1-cell expansion remains critically dependent on MALT1 protease activity, MZB cell expansion appears to rely on alternative signaling pathways capable of bypassing MALT1 proteolytic function.

Given our identification of B1 cells as cells of origin of murine MCL-like lymphomas, we hypothesized that genetic ablation of Malt1 or inactivation of its protease function would prevent SOX11-driven lymphomagenesis. However, B cell malignancies still emerged under both conditions, revealing two distinct outcomes. Some mice developed non-MCL-like lymphomas, potentially reflecting malignant transformation of alternative B cell populations following p53 deletion in early B cell progenitors. In contrast, MCL-like lymphomas that emerged despite genetic disruption of MALT1 exhibited evidence of selective pressure to retain or restore MALT1-dependent signalling. Together, these observations suggest that MALT1 protease activity is particularly important for SOX11-driven B1a/MCL-like lymphomagenesis, while its disruption may favor the emergence of alternative B cell malignancies.

SOX11-driven preclinical models described here and previously by others^41,42^, have provided a framework for identifying therapeutic strategies aimed at either directly targeting SOX11 or exploiting downstream vulnerabilities associated with the B1-cell program. Direct therapeutic targeting of SOX11 has been explored through the identification of small-molecule inhibitors that interfere with its binding to the DNA minor groove, thereby suppressing its transcriptional activity^70^. Although subsequent studies demonstrated that pharmacological inhibition of SOX11 reduces MCL tumor growth in vivo without significant toxicity^71^, the relatively high micromolar concentrations required to achieve anti-lymphoma activity *in vitro* raise concerns regarding the clinical translatability of this inhibitor and underscore the need for more potent SOX11-targeting compounds. An alternative therapeutic strategy is to exploit molecular dependencies associated with the innate-like B cell program driven by SOX11. In this context, our findings highlight MALT1 protease activity as a therapeutic vulnerability in MCL, consistent with previous preclinical studies demonstrating that pharmacological MALT1 inhibition impairs MCL-cell survival and tumor growth both *in vitro* and *in vivo*^11,72^. These observations have motivated the clinical development of selective MALT1 inhibitors for B cell malignancies. Notably, a first-in-human phase I trial of safimaltib in relapsed/refractory B cell malignancies demonstrated preliminary clinical activity, including a durable response exceeding one year in a patient with MCL^73^. Additional MALT1 inhibitors, including SGR-1505, ABBV-525, and REC-3565, are undergoing early-phase clinical evaluation in B cell malignancies. Collectively, these findings identify MALT1 protease activity as a potential molecular vulnerability linking innate-like B cell development to MCL pathogenesis and support its therapeutic targeting in MCL.

Although SOX11 expression is a defining feature of conventional MCL^33^ and is primarily regulated through epigenetic mechanisms rather than recurrent genetic alterations ^74^, its precise contribution to MCL pathogenesis remains incompletely understood. Here, we demonstrate that SOX11 promotes MCL-like lymphomagenesis through three distinct, potentially complementary mechanisms: (i) expansion of pre-existing, early-generated B1 cells, (ii) diversion of developing B cell progenitors toward a B1a fate, and (iii) direct reprogramming of differentiated mature conventional B2 cells into B1a-like lymphoma-initiating cells. Despite their distinct developmental origins, these mechanisms converge on the expansion of an innate-like B cell compartment characterized by self-reactive BCR repertoires and intrinsic self-renewal capacity, thereby creating a cellular environment permissive for malignant transformation and accelerating MCL-like disease development. Notably, the ability of SOX11 to reprogram mature B2 cells demonstrates an unexpected degree of lineage plasticity within the B cell compartment and suggests that acquisition of B1a-like features, rather than developmental origin per se, may represent the critical determinant of malignant susceptibility.

These findings raise the intriguing possibility that a similar mechanism contributes to human MCL pathogenesis. Stochastic or epigenetically driven activation of SOX11 in conventional B cells could promote their reprogramming toward a B1a-like state, generating a self-renewing population particularly susceptible to oncogenic transformation. This hypothesis is consistent with the observation that both MCL and chronic lymphocytic leukemia (CLL), two B cell malignancies linked to B1-cell origins in experimental mouse models^9–11^, frequently exhibit stereotyped BCR repertoires^75,76^, suggesting shared mechanisms of antigen-driven selection and signaling. However, whether a direct human counterpart of murine B1a cells exists remains unresolved. Although prenatal human B1-like cells expressing CD5, CD27, and CD43 have been proposed^77^, with more recent spatial transcriptomic analyses providing additional support for their existence^78^, their identity, developmental origin, and functional equivalence to murine B1a cells remain controversial.

In summary, our findings identify SOX11 as a key regulator of B cell developmental plasticity that promotes innate-like B1a-cell identity through the expansion, lineage specification, and reprogramming of distinct B cell populations. By linking these processes to the initiation of MCL-like lymphomas, we establish a mechanistic connection between SOX11-driven developmental reprogramming, innate-like B cell biology, and malignant transformation. These findings provide a new framework for understanding the cellular origins of MCL and suggest that acquisition of an innate-like, self-renewing B cell state may represent a critical step in SOX11-driven lymphomagenesis.

## Methods

### Murine MCL-like models

*R26-SOX11* mice, with conditional SOX11 overexpression and eGFP reporter, were described in detail in the accompanying paper. To induce lymphocyte-specific or B cell specific SOX11 expression, *R26-SOX11^tg/tg^* mice were crossed with CD2-iCre^44^ (JAX 008520) or Mb1-Cre^45^ animals (JAX 003802), respectively, thus originating the *R26-SOX11^tg/tg^*;*CD2-iCre^tg/+^* (*SOX11^CD2^*) and *R26-SOX11^tg/tg^*;*Mb1-Cre^tg/+^* (*SOX11^Mb1^*) strains. *SOX11^Mb1^* mice were crossed to *p53^fl/fl^* mice^79^ to generate *R26-SOX11^tg/tg^*;*p53^fl/fl^*;*Mb1-Cre^tg/+^* (*SOX11/p53^Mb1^*). These mice were subsequently crossed with mice carrying either a conditional *Malt1* knockout allele (*Malt1^fl/fl^*) ^80^, or a protease-dead *Malt1* allele *(Malt1^PD^*^/+^; harboring the C472A mutation that abolishes MALT1 protease activity)^81^, to generate *SOX11/p53^Mb1^;Malt1^fl/fl^* and *SOX11/p53^Mb1^;Malt1^PD/fl^ mice,* respectively. Alternatively, *R26-CreERT2^tg/+^* mice^66^ mice were used to generate *SOX11^tg/+^;p53^fl/fl^;R26-CreERT2^tg/+^* mice. Genotyping was performed using the primers listed in Table S3. We monitored aging cohorts and plotted their survival using a Kaplan–Meier survival curve while testing for statistically significant differences using the log-rank Mantel–Cox test. All animal experiments were approved by the Animal Experiments Ethics Committee of the University Hospital of Ghent.

### Single-cell RNA and feature-barcode sequencing (CITE-seq)

#### Samples and library preparation

Freshly isolated PerC, spleen and BM cells from 16-week-old *SOX11^CD2^* mice and Cre-negative littermate controls were washed with RPMI 1640 medium (Gibco) supplemented with 1% penicillin/streptomycin and 1% L-glutamine (Gibco) and counted. PerC and spleen were profiled from three SOX11CD2 and three control mice; BM was profiled from three SOX11CD2 mice and one control mouse. One million live cells per sample were washed with Cell Staining Buffer (BioLegend), blocked with TruStain FcX (BioLegend; 10 min, 4 °C) and stained with the TotalSeq™-A Mouse Universal Cocktail v1.0 (BioLegend; 30 min, 4 °C, in the dark). Cells were resuspended in buffer containing propidium iodide (Merck Life Science) and live cells were sorted on a BD LSRII or BD FACSFusion (BD Benelux) using a 100-µm nozzle. For each sample, 125,000 viable cells were loaded onto a 10x Genomics Chromium Controller for droplet generation with the Chromium Next GEM Single Cell 5ʹ Kit v2 (10x Genomics). Gene expression (GEX), feature-barcode (antibody-derived tag, ADT) and TCR V(D)J libraries were prepared using the corresponding 10x Genomics Library Construction Kit and Chromium Single Cell Mouse TCR Amplification Kit according to the manufacturer’s instructions, and sequenced on an AVITI24 instrument (Element Biosciences). TCR V(D)J libraries were not used in this study and are reported in the accompanying manuscript.

#### Read processing, aggregation and quality control

Sequencing reads were processed with the 10x Genomics Cell Ranger pipeline (v9.0.1). Samples from each organ were aggregated with sequencing-depth normalisation into a common count matrix, yielding paired GEX and antibody-capture matrices per organ; the aggregation barcode suffix encodes the sample of origin and was used to recover animal identity, which was cross-checked against the genotype records. Cell Ranger-derived dimensionality reductions and clusterings were inspected in Loupe Browser (v9.0). Downstream analysis was performed in R 4.3.3 with Seurat v5. Cells were retained with at least 100 detected genes (min.cells = 1, min.features = 100). Per-sample quality thresholds were set from the median absolute deviation (MAD) of log10-transformed metrics, with fixed lower bounds to avoid discarding low-UMI granulocytes: minimum 200 genes and 400 UMIs or the 3-MAD lower bound, whichever was higher; an upper bound at 5 MAD on log10 UMIs; a mitochondrial-content ceiling of min(25%, max(10%, 4-MAD upper bound)); and ADT-based filters on total ADT counts (4-MAD lower bound) and on the isotype-control fraction. Heterotypic doublets were identified per sample with scDblFinder and removed. RNA counts were log-normalised and the top 3,000 variable features selected and scaled; ADT counts were normalised by per-cell centred log-ratio (CLR, margin 2) transformation and scaled, with isotype controls excluded from the ADT principal-component analysis.

#### Whole-organ annotation and compositional analysis

For the whole-organ analysis, no lineage gating was applied. A weighted-nearest-neighbour (WNN) graph was built from the RNA and ADT principal components and used for UMAP embedding and clustering. Cells were annotated hierarchically: compartment-level labels were assigned per cell with SingleR against the ImmGen reference (celldex, main labels), smoothed over fine WNN clusters and cross-validated against curated RNA and ADT compartment signatures; each compartment was then re-embedded and sub-clustered over a Louvain resolution sweep, and subtypes were named from curated RNA + ADT signatures scored on cluster means, deferring to an independent SingleR ImmGen fine label on the cluster pseudobulk where signatures were ambiguous. Sub-clusters flagged for mixed-lineage transcripts or elevated doublet scores were excluded from differential-expression analyses.

Differential abundance was assessed with the mouse as the unit of replication. Per-mouse proportions of each population were logit-transformed and tested with propeller (speckle) using limma with robust empirical-Bayes moderation, including preparation batch as a covariate where both genotypes were represented in each batch (PerC and spleen), and Benjamini–Hochberg correction across populations within each organ; a Welch t-test on the untransformed per-mouse proportions is reported alongside. Because proportions are compositional and the B1a expansion compresses all other shares, abundance was additionally tested using two alternative denominators: all cells excluding B1a and B1b, and non-Cre-targeted (microenvironment) cells only. Neighbourhood-level differential abundance was computed with miloR on the WNN k-nearest-neighbour graph (k = 20, refined sampling, design ∼ batch + condition), with graph-overlap FDR weighting; neighbourhoods with a spatial FDR below 0.1 were considered differentially abundant. Bone-marrow samples include a single control animal; all bone-marrow statistics are therefore exploratory and are reported as such.

#### B cell gating, clustering and differential expression

For the B cell-focused analysis, bona fide B-lineage cells were identified within each organ using a threshold-based gate applied jointly to protein and RNA. A cell was called B-lineage if it exceeded the positivity threshold for the B cell ADT marker (CD19) or the plasma-cell ADT marker (CD138), or for the corresponding RNA modules (B lineage: Cd19, Ms4a1, Cd79a, Cd79b, Pax5, Ebf1, Bank1, Cd74; plasma cell: Sdc1, Jchain, Mzb1, Xbp1, Prdm1, Derl3, Igha, Ighg1, Ighg2b), and was not simultaneously positive for T/NK/myeloid markers at both the protein (CD3, NK1.1) and the RNA (Cd3d, Cd3e, Trac, Trbc1, Trbc2, Cd4, Cd8a, Cd8b1; Lyz2, S100a8, S100a9, Itgam, Csf1r, Adgre1) level. Positivity thresholds were set automatically per organ and per marker by Otsu’s method on the intensity distribution, falling back to the 90th percentile where a bimodal fit was not obtainable. This retained 39,472 splenic, 105,417 peritoneal and 12,637 bone-marrow B-lineage cells, of which 95%, 95% and 80% respectively were called concordantly by protein and RNA.

The gated B cell compartment was re-processed independently on both modalities. Clustering used principal components of the full antibody panel (dimensions 1–10) at an organ-specific resolution chosen from a resolution sweep (spleen 0.50, PerC 0.60, BM 1.00), followed by t-SNE and UMAP embedding; RNA was re-normalised and embedded (3,000 variable features, dimensions 1–20) and retained for marker and differential-expression analysis, but RNA-based clustering was not used for the final cluster definitions. Clusters dominated by residual doublets or ambient signal were excluded from downstream analysis (spleen 5, 8, 9; PerC 7, 9, 10, 11; BM 8, 9, 11, 12, 14, 15, 16). Cluster-defining markers were derived with FindAllMarkers, applying an average-expression cut-off of 0.5 during selection of cluster-specific genes. For Figure S11, bone-marrow B cell progenitors were re-clustered separately using the same approach.

#### Differential expression, functional enrichment and gene-set enrichment analysis

Differential expression between SOX11-overexpressing and control cells was computed within each organ and population using Wilcoxon rank-sum tests (FindMarkers; logfc.threshold = 0, min.pct = 0.05); genes with an adjusted p-value below 0.05 were considered significant and directional signature gene sets were defined at |log2FC| ≥ 0.25. Cross-organ consensus signatures were derived by intersecting per-organ differentially expressed features. Cell-level tests were used only to characterise clusters and to define signatures; all genotype-level inference on abundance and on pseudobulk expression used the mouse as the unit of replication. For mouse-level expression testing, counts were summed per population and per animal and analysed with edgeR quasi-likelihood tests. Functional interpretation used clusterProfiler (v4.14.4) with MSigDB gene sets retrieved through msigdbr (Mus musculus; Hallmark and GO:Biological Process collections), applying over-representation analysis (Benjamini–Hochberg-adjusted, cut-off 0.1) and pre-ranked gene-set enrichment analysis (adjusted-p cut-off 0.25).

#### Projection of murine signatures onto human B cell lymphoma cohorts

A SOX11-associated gene programme was derived from the murine peritoneal B1-cell CITE-seq data by contrasting SOX11CD2 with control B1 cells (adjusted p < 0.05, |log2FC| > 0.5, expressed in more than 10% of cells; SOX11 and immunoglobulin genes excluded). Positively associated genes were mapped to human orthologues and scored by single-sample gene-set enrichment analysis (ssGSEA) in purified peripheral-blood leukemic B cells from GSE79196 (n = 189). Differences between conventional MCL and each other entity were tested with two-sided Wilcoxon rank-sum tests.

#### Comparison with the LIN28B/let-7 program

Genes altered by Lin28b transduction of bone-marrow pro-B cells and by let-7 transduction of fetal-liver pro-B cells (Zhou et al., 2015, Dataset S11) were selected by fold-change threshold (|log2FC| ≥ 1.5; two replicates per condition, no p-values available in the source dataset) and compared with the SOX11 datasets. Because the source gene set was selected on fold change alone, significance is shown only for the two SOX11 datasets, which derive from replicated statistical tests.

#### Software and data availability

Analyses were performed in R 4.3.3 with Seurat v5.2.1/5.4.0, speckle, miloR, limma, edgeR, scDblFinder, SingleR/celldex, clusterProfiler v4.14.4 and msigdbr. Random seeds were fixed for all stochastic steps (clustering, dimensionality reduction, doublet calling, neighbourhood sampling). Raw and processed single-cell data have been deposited in GEO under accession [XXXXXX].

### Flow cytometry

For flow cytometry, 1 × 10^6^ cells were stained at 4°C in the dark with antibodies (Table S4) or rhodamine-containing 1,2-dioleoyl-sn-glycero-3-phosphocholine/cholesterol liposomes (FormuMax Scientific). Intracellular staining of phospho-BTK was performed after fixing and permeabilizing the cells with a Foxp3 transcription factor–staining buffer set (eBioscience). Cells were sorted on FACSAria II (BD Biosciences) and FACSAria Fusion (BD Biosciences) flow cytometers. Data were acquired on a cell analyzer (LSRFortessa; BD Biosciences) and analyzed using FlowJo software (FlowJo).

### Histology

Tumors were fixed with 4% paraformaldehyde, embedded in paraffin and sectioned. Tissue sections were deparaffinized and rehydrated. For histology, slides were stained with hematoxylin and eosin (H&E).

### RNA-extraction, RNA sequencing and RT-qPCR

For RNA sequencing (RNA-seq), lymphomas or healthy tissues were harvested and processed into single-cell suspensions using 70 µm cell strainers. RNA was extracted from using ‘miRNeasy Mini’ (Qiagen) or ‘miRNeasy Micro’ (Qiagen) kits, with on-column DNAase digestion performed according to the manufacturer’s instructions. RNA quality was assessed on a Fragment Analyzer (Agilent), the RNA was converted to cDNA, and the barcoded cDNA libraries were amplified (Lexicon) and analyzed by next-generation sequencing (Illumina). For RNA-seq data analysis, quality control was performed using fastQC and the reads were aligned to the murine genome GRCm38 using Tophat2. DESeq2 was used for differential expression analysis of RNA-seq data.

### ATAC samples processing and analysis

Fresh splenic *SOX11/p53^Mb1^* or *p53^Mb1^* lymphomas were dissociated and 100,000 cells were resuspended in 1×PBS, and centrifuged at 500 g for 5 min at 4 °C. The cell pellet was washed twice with PBS (300 µL per wash). A transposase 50 µl reaction mix was prepared using 2x TD buffer, 2.5 µL Illumina Tagment DNA TDE1 transposase, and 0.5 µL of 1% digitonin. Cells were resuspended in transposase mix and were incubated for 30 min at 37°C at 400 rpm. The DNA was purified using the DNA Clean & Concentrator Kit (Zymo, D40130) and measured using Qubit 2.0. Samples were analyzed by next-generation sequencing (Illumina), yielding paired end reads, 75 nucleotides in length per sample, ATAC-seq libraries were analyzed using the nf-core/atac-seq pipeline v. 2.1.2. Briefly, reads were trimmed using TrimGalore before mapping to the mouse genome (mm10) with bwa. Duplicate and otherwise suspicious reads were filtered out using Picard, bigwig files generated with BEDtools, and MACS2 used for peak calling. ATAC data were visualized in IGV.

### Detecting secreted IgM levels

To detect secreted IgM levels in vitro, PB was collected from three control or from three *SOX11^Mb1^* mice. After centrifugation (10 min; 10,000 revolutions per minute; 4°C), the supernatant was isolated, diluted 20,000× and 200,000× and measured using the Mouse/Rat IgM SimpleStep ELISA Kit (ab215085; Abcam).

### Immunoblot

Cells were lysed in radioimmunoprecipitation assay buffer (50 mM Tris-HCl, pH 7.6, 150 mM NaCl, 1 mM EDTA, 1% [vol/vol] NP-40, 0.5% sodium deoxycholate, and 0.1% SDS) with an additional 1% Triton X-100 plus phosphatase and protease inhibitors. 60 µg protein lysate (in Laemmli buffer) was separated by SDS-PAGE on 10% polyacrylamide gels and blotted onto nitrocellulose transfer membranes (PerkinElmer) that were incubated with antibodies for specific protein detection: anti-CYLD (E10; Santa Cruz Biotechnology), anti-MALT1 (H-300; Santa Cruz Biotechnology), anti-BCL10 (sc-5273; Santa Cruz Biotechnology), and anit-N4BP1 (ab106649; Abcam). The polyclonal rabbit antibody specifically recognizing cleaved CYLD was produced by Eurogentec. The anti-cleaved BCL10 antibody was a gift from Dr. M. Baens (Catholic University of Leuven, Leuven, Belgium). Actin was used as a loading control with mouse HRP-coupled anti-actin mAb (sc-47778; Santa Cruz Biotechnology). Incubation with primary antibodies was followed by incubation with HRP-coupled secondary antibodies and images were obtained by chemiluminescent reaction with West Dura substrate (Thermo Fisher), acquired using ChemiDoc (BioRad), processed and analyzed using the ImageLab software (BioRad).

## Author contributions

TP, PVV and SG: conceived research

TP and SG: wrote the paper

TP, HDW, IF, KTC, LP, AA, ST, IK, JVD : data collection and analysis.

WD, CDV, FO, GR, RB, FS, PN, JS: supervision, contributed new reagents, models or analytic tools.

## Acknowledgments

We thank the UGent Core ARTH animal facilities and Core Flow Cytometry for their technical support.

